# TANGOFold: a tangent-space conditional displacement model for protein dynamics across time, temperature and experiment

**DOI:** 10.64898/2026.12.29.777258

**Authors:** Guixing Ma, Huiling Cao

**Affiliations:** Department of Biochemistry, SUSTech Homeostatic Medicine Institute, School of Medicine, Shenzhen Key Laboratory of Cell Microenvironment, Key University Laboratory of Metabolism and Health of Guangdong, Southern University of Science and Technology, Shenzhen 518055, China

## Abstract

Protein structures are usually reported as single conformations, yet function depends on motions over time and temperature. We introduce TANGOFold, a tangent-space conditional displacement model that converts a folded structure into a horizon- and temperature-conditioned forecast of future contacts and local Cα displacements, anchored by a structure-derived mobility prior (SMP). On held-out ATLAS trajectories, contact AUC reached 0.991–0.995 with lower Brier scores than persistence; a horizon-dependent full-CA recipe reduced RMSD from 1.186/1.711/2.186 Å to 1.087/1.571/1.858 Å. Temperature conditioning transferred to mdCATH, and a centered conditional flow reached 90% conformal coverage while reducing ECE from 0.027 to 0.004. Across five experimental benchmark panels, SMP ranked displacement direction correctly in 616 of 631 tests (97.6%; 95% CI 96.1–98.6%), and SMP–ANM disagreement tracked prediction error across NMR and cryo-EM data. Full-CA temperature extrapolation and absolute kinetics remain unsupported. These results indicate how far one folded structure can support a calibrated dynamics forecast.

## Introduction

Folded proteins populate multiple conformational states. Motions range from side-chain fluctuations to loop rearrangements and domain reorientation, and underpin catalysis, allostery and ligand recognition. They depend on packing, contact geometry and the energy landscape ^1–4^, and proteins with similar folds can differ substantially in flexibility. NMR relaxation, NOE and S^2^ measurements report solution dynamics ^5,6^, while molecular dynamics trajectories resolve atomic motion over time and temperature ^7–11^. Both have limited coverage: experiments examine selected proteins and conditions, and long or multi-temperature simulations remain expensive. Structure prediction now provides accurate conformations ^12–14^, but static coordinates do not specify the direction or amplitude of a future change. Equilibrium flexibility, transition probabilities and displacements conditioned on time or temperature are distinct quantities; conflating them complicates comparisons across structure-based models.

Structure-based models have largely addressed equilibrium flexibility. Anisotropic network models relate local geometry to covariance ^15,16^, and learned residue-level models predict mobility or directional preference from a structure ^17–19^. Dynamic contact maps and mutational effects are estimated from sequence and structure ^20,21^, while generative models such as BioEmu, BioEmu2, AlphaFlow and IDPFold2 sample conformational ensembles ^22–25^. These approaches address related but different targets: harmonic models provide equilibrium covariance without directed change, residue-level profiles rank flexibility without predicting future contacts, and ensemble generators sample distributions without conditioning on a horizon or temperature. None provides a conditional forecast of future contacts or local displacements from one structure at a specified time and temperature. Evaluating such a model requires held-out time intervals, unseen temperatures and external transition datasets such as DANCE and the low-identity PED panel ^26,27^, rather than correlations with static flexibility alone. Flow matching offers a way to learn a residual distribution around an anchor in this setting ^28^.

We developed TANGOFold to determine how much of a future contact or displacement can be inferred from one structure at a specified time and temperature, and when that inference becomes unreliable. The folded structure provides a fixed anchor, separating a static flexibility prior from a conditional displacement layer; no new trajectory is required for each query. Its static component, SMP, maps local geometry, contact density and graphlet descriptors to a residue-level mobility profile without dynamics labels. A conditional layer operates in local residue frames and an ANM tangent space to predict future contact transitions and local Cα displacements for a specified horizon and temperature. A centered flow models residual uncertainty around the anchor without shifting its mean. Because the components are separable, each can be tested or replaced independently, and prediction errors can be traced to the prior or the conditional layer. We separately evaluate SMP on five external transition panels, the conditional layer on held-out time, temperature and external contact sets, and the flow on its uncertainty calibration. The model also flags queries outside its training range, where predictions are less reliable and should be interpreted with caution. Where possible, predictions are reported with calibrated intervals, and failure boundaries alongside aggregate metrics, so that users can judge whether the model is suitable for their system.

## Results

TANGOFold separates the static information contained in a folded structure from the part of a future conformation that requires a conditional prediction. SMP is the static, structure-derived anchor and is evaluated on the five external transition panels and on the NMR/RelaxDB comparisons. The tangent-space conditional layer is evaluated on held-out time and temperature (Figs. 4 and 5) and on external contact sets (Fig. 4h–j); the centered conditional flow is evaluated for uncertainty calibration (Fig. 6j–l). Unless stated otherwise, the external transition-panel results below report SMP, not the conditional displacement layer.

### The static SMP prior captures intrinsic flexibility and NMR order parameters

SMP is the static component of TANGOFold. For each residue it combines local geometry, contact density and graphlet descriptors from a single structure to produce a mobility score, without using dynamics labels during training. On NMR214, pooled and within-group Pearson correlations were 0.796 and 0.846. Combining ANM with DCCM gave 0.704, and stacking SMP with ANM, DynaProt and BackFlip increased the within-group correlation to 0.866 (Fig. 2a–d) ^15,17,18^. Feature-block ablation showed that no single block was sufficient and that the full combination outperformed the x, pc and gdv variants. Permutation importance was highest for nearest-neighbour distances, local radius of gyration and contact density, whereas B-factor z and graph topology contributed little (Fig. S1a).

We next tested whether this ranking extended beyond the training set. Across 90 RelaxDB entries (84 non-overlapping clusters), the mean within-protein Pearson correlation between predicted mobility and NOE-derived dynamics was −0.561, and 97.8% of entries had the expected negative sign; the mean was −0.548 for the 74 entries below 30% identity to NMR214. A 41-protein blind panel increased RelaxDB to 131 proteins, with a combined mean of −0.520 and 97.7% negative. BMRB yielded a combined mean of −0.433 across 20 proteins and 129 residue pairs (S^2^, −0.398; NOE, −0.464). Two retrospective checks of frozen predictions also had the expected sign: 1PGA/GB1 (n=56) reached ρ=0.411 with a residual-adapted prediction at α=0.1 (SMP alone, 0.417; two-sided p=0.0017), whereas 1BPI/BPTI (n=52) reached ρ=0.239 (two-sided p=0.0874), a weak value sensitive to terminal residues. Only these two of 28 frozen candidates had testable public order-parameter data.

### Amplitude and homology limits of SMP

In five experimental transition benchmarks, SMP ranked the direction of per-residue displacement correctly in 616 of 631 panel-level tests (97.6%; naive Wilson 95% CI 96.1–98.6%). These 631 tests are five panels rather than 631 independent proteins: domain motion contributed 40 pairs from 35 unique proteins, DANCE contributed 233 pairs spanning 434 unique PDB entries among 466 endpoints, and the corrected UNICORNE, low-identity PED and family-transfer panels contributed 168, 28 and 162 unique proteins, with no identifier overlap between corrected UNICORNE and family-transfer. A cluster bootstrap across these protein/PDB units gave 96.4–98.7%, and a random-effects logit model gave 97.3% (95% CI 94.3–98.8%; I²=44.4%). SMP was positive in 40/40 domain-motion pairs (mean Spearman 0.367, bootstrap 95% CI 0.320–0.411), 228/233 DANCE transitions (mean 0.428, 0.403–0.453) and 167/168 informative UNICORNE multi-conformer proteins after chain remap (mean 0.4705, 0.443–0.496), and it outperformed an ANM baseline on the two transition benchmarks. On the 115-pair DANCE pilot, mean Spearman was 0.453, compared with 0.336 for BioEmu2 and 0.356 for IDPFold2 (Fig. 3g); this comparison evaluates the static prior only, because the conditional flow is not designed as an ensemble generator. Figure 1f shows two low-identity ensembles, 2LOM/HIGD1A and 5ZUZ/Rok, whose deposited 20-model spreads SMP ranks at ρ=0.84 and 0.89. Figure 3h shows four DANCE pairs, 6Z5L/7JM3, 8QBR/8QBW, 8TIF/8TIB and 6J6K/7DY0; per-residue ρ was 0.65, 0.63, 0.60 and 0.58 for SMP and 0.38, 0.48, 0.46 and 0.51 for ANM.

**Fig. 1.**
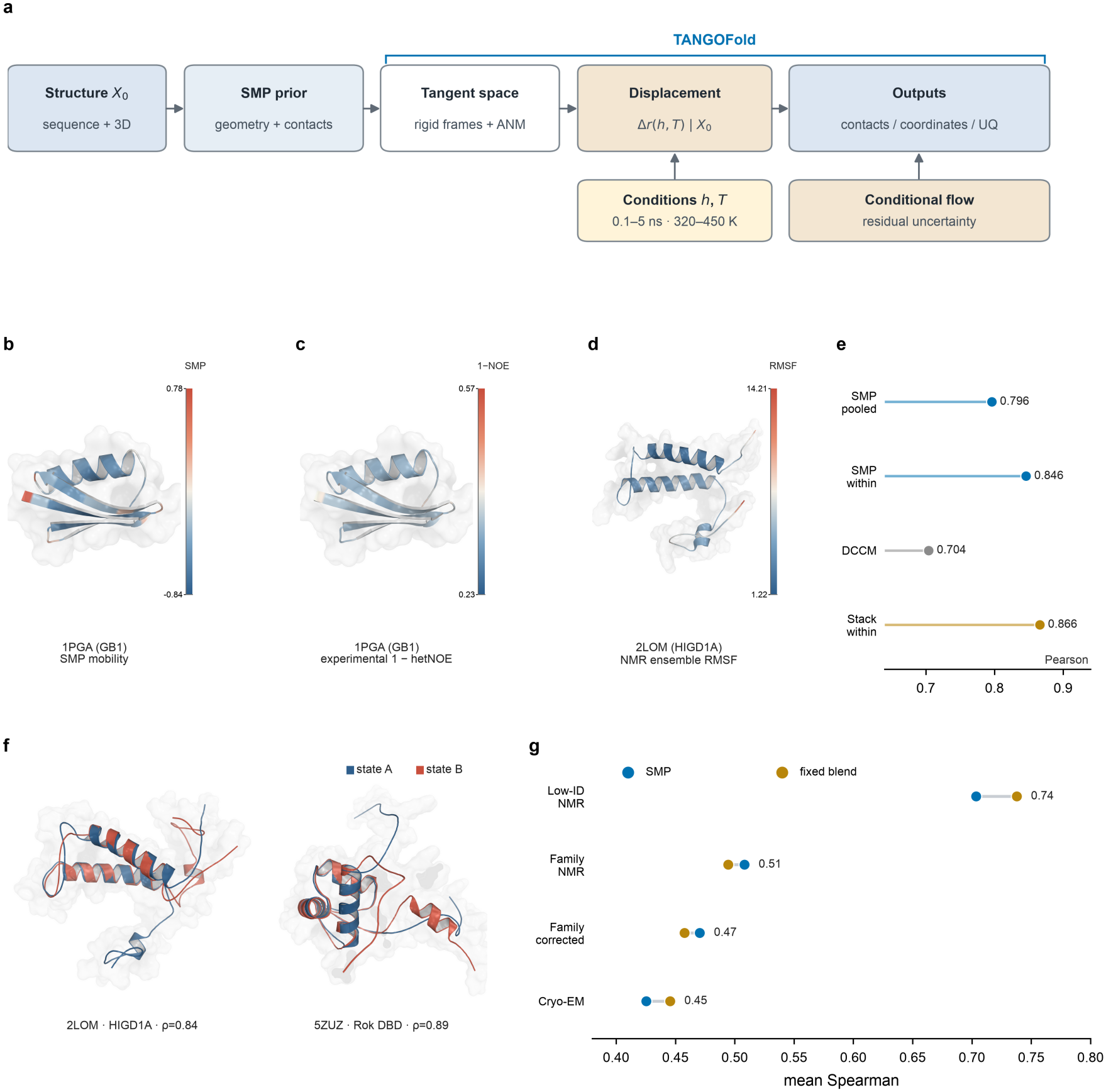
TANGOFold design, structural readouts and study overview. (a) Native schematic: structure, static SMP prior, tangent-space geometry, conditional displacement with horizon h and temperature T, conditional flow and outputs. (b, c) Same 1PGA/GB1 fold rendered in one orientation and coloured by SMP-predicted mobility (b) and experimental 1 − hetNOE (c); blue-to-red denotes low-to-high mobility and each colorbar gives the plotted range. (d) 2LOM/HIGD1A NMR ensemble rendered as a ribbon coloured by backbone RMSF (colorbar in Å). (e) Static performance on NMR214: SMP pooled/within-group Pearson, ANM+DCCM covariance and SMP+ANM+DynaProt+BackFlip stack within-group Pearson; external NMR correlations are in Fig. 2. (f) Additional low-identity PED examples: 2LOM/HIGD1A and 5ZUZ/Rok DNA-binding domain; two representative 20-model conformers are superimposed in blue (state A) and coral (state B) (SMP per-protein ρ=0.84 and 0.89). (g) External benchmark dot plot comparing SMP with the fixed 0.5 blend. SMP is the static anchor; the conditional layer and calibration are evaluated in Figs. 4–6. Structure plates are PyMOL renders; all labels are native figure text.

**Fig. 2.**
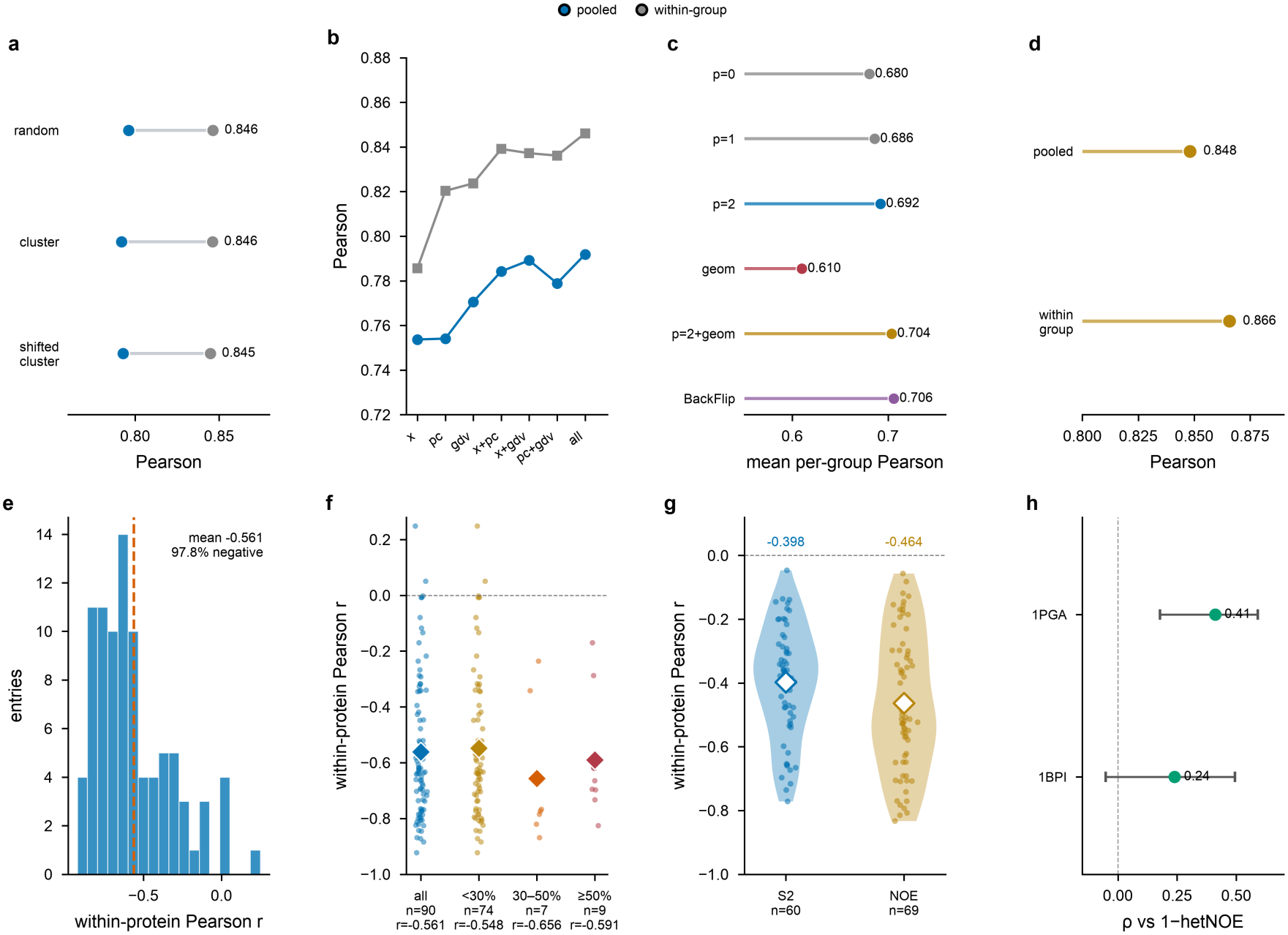
Static SMP prior and external NMR validation. (a) SMP split performance; (b) feature-block ablation (x, sequence/contact; pc, contact-pattern; gdv, graphlet-degree vector); (c) ANM/DCCM comparison (p=0/1/2 is the covariance power); (d) external-prior stack; (e) RelaxDB NOE distribution; (f) RelaxDB identity-stratified means; (g) BMRB S^2^/NOE; (h) retrospective public 1PGA/1BPI order-parameter checks. The SMP permutation-feature-importance panel is in Supplementary Fig. S1a. SMP is a mobility prior, not a kinetic model; static ensemble RMSF/DCCM are ensemble statistics.

**Fig. 3.**
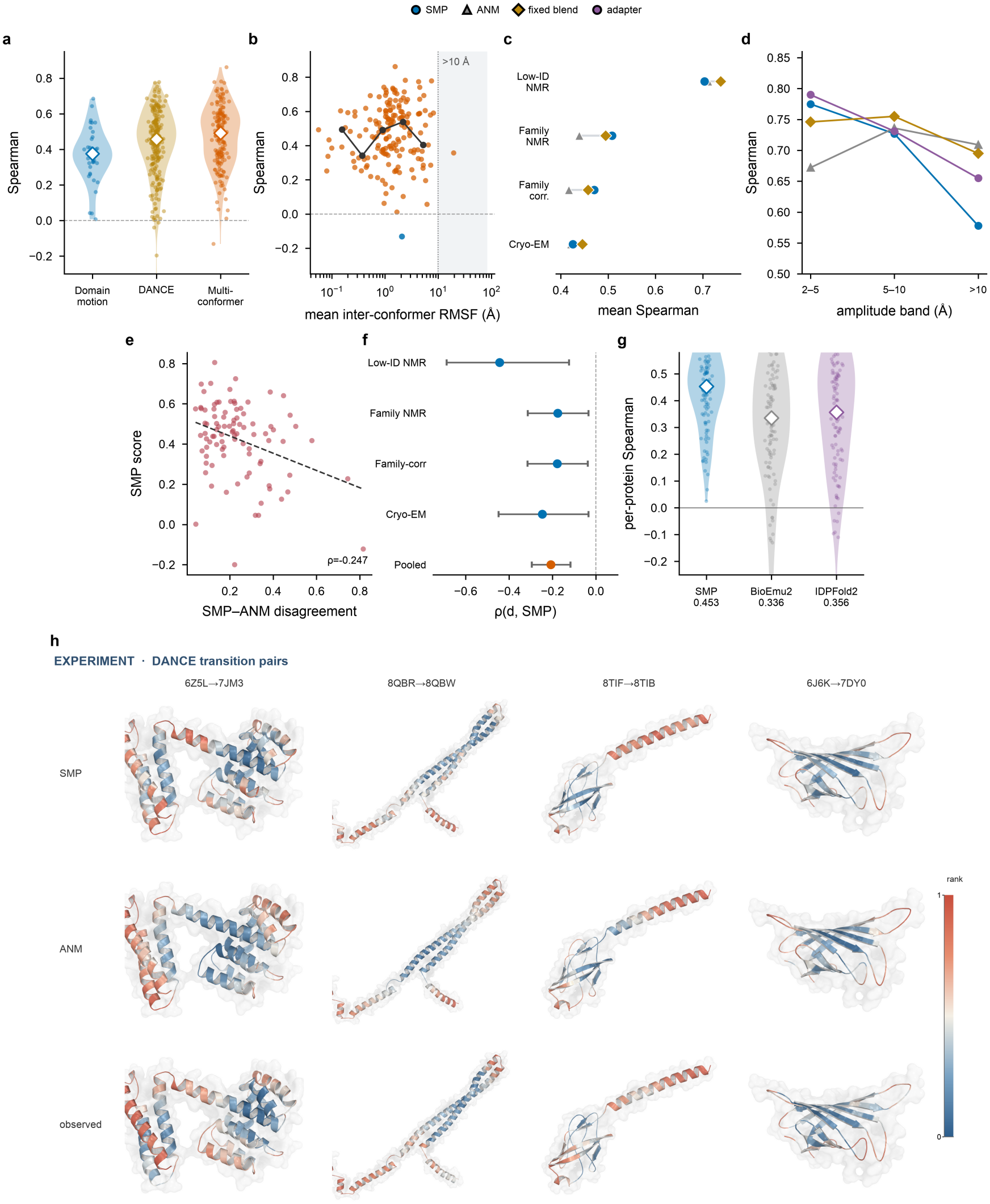
External experimental benchmarks and scope. (a) Domain-motion, DANCE and corrected multi-conformer distributions; (b) amplitude dependence scatter; (c) external summary of four static-prior comparison panels: low-identity NMR, family-transfer NMR, corrected family-transfer NMR and cryo-EM; (d) low-identity NMR amplitude bands; (e) cryo-EM SMP–ANM disagreement (ρ=−0.247, p=0.017); (f) cross-panel reliability forest; (g) external generator baselines on the 115-pair DANCE pilot. Per-protein SMP distributions across external panels are in Supplementary Fig. S1b. Fixed blend is the external low-identity default; adapter is family-transfer. (h) Experiment axis: four DANCE pairs, 6Z5L/7JM3, 8QBR/8QBW, 8TIF/8TIB and 6J6K/7DY0: SMP-predicted mobility (left), ANM-predicted mobility (middle) and observed Cα displacement (right) on the same structure, rank-coloured blue-to-red (colorbar: within-protein rank 0–1). Per-residue Spearman ρ (SMP/ANM): 0.65/0.38 (6Z5L), 0.63/0.48 (8QBR), 0.60/0.46 (8TIF) and 0.58/0.51 (6J6K).

The low-identity and high-amplitude regimes exposed limits of SMP. On the strict low-identity PED NMR panel (n=28; maximum identity <30%), SMP reached 0.7036, below ANM (0.7111) and a fixed SMP/ANM rank blend (0.7378); an adapter reached 0.7291. On the family-transfer panel (n=162) and its corrected version (n=168), SMP reached 0.5082 and 0.4705, above ANM (0.4388 and 0.4169) and fixed blend (0.4945 and 0.4576); the family-transfer adapter reached 0.5146 on the n=162 panel. Stratification by displacement amplitude revealed a crossover. SMP was higher than ANM in most lower-amplitude bands, whereas above 10 Å ANM was higher wherever that stratum had sufficient proteins (low-identity >10 Å, n=7: 0.578 vs 0.709; family-transfer >10 Å, n=3: 0.205 vs 0.602). These groups are small, so the crossover is descriptive; fixed rank blending remains the safer default, and an oracle switch above 10 Å provided only marginal gains.

We also evaluated an exploratory SMP-anchored residual adapter. On an independent cryo-EM panel (93 proteins, 520 state pairs), it reached 0.4384 at α=0.1 versus 0.4254 for SMP (Δ +0.0130, 95% CI +0.0033 to +0.0229), but it did not outperform the fixed blend (0.4456), showed no gain above 5 Å and did not transfer from cryo-EM retraining to the low-identity panel. A post-hoc homology-aware rule that uses the adapter at ≥30% identity and the fixed blend otherwise matched the best method on all four primary panels; because this rule was selected after inspecting the results, it requires independent validation. The cryo-EM panel also showed that SMP–ANM disagreement correlates with SMP error (ρ=−0.247, p=0.017). Pooled across four panels, the correlation was −0.208 (95% CI −0.295 to −0.117), with a descriptive difference between 2-state (−0.068) and ≥3-state proteins (−0.355; p=0.167). Gating on this score still did not beat the fixed blend. These results characterize the static anchor, which is not a temporal model; the conditional layer is assessed below.

### TANGOFold predicts future contacts and local displacements on held-out time and external contact sets

On ATLAS, contact discrimination remained high when entire time blocks were withheld: AUC was 0.995, 0.993 and 0.991 at 0.1, 1 and 5 ns, while Brier score decreased from 0.0263, 0.0310 and 0.0346 for persistence to 0.0181, 0.0211 and 0.0235. Withholding horizons, or proteins, time and horizon together, yielded AUCs of 0.987–0.995, indicating that performance was stable across splits. To test generalization to unseen proteins, we evaluated the ATLAS-40-trained model on 13 additional ATLAS chains not used in any training or split: across 1,096,458 external contact-horizon rows, AUC was 0.9953/0.9938/0.9918 at h=1/10/50 versus 0.9508/0.9444/0.9374 for persistence, and Brier was 0.0198/0.0223/0.0250 versus 0.0283/0.0320/0.0362 (Supplementary Table S15). As independent-protocol checks, the ATLAS-40-trained contact model was evaluated zero-shot on two MD trajectories outside ATLAS and mdCATH: adenylate kinase (CHARMM27, 214 residues, 1 µs, 240 ps per frame) and the membrane protein NhaA (500 ns, 100 ps per frame). AUC was 0.9931/0.9918/0.9891 for AdK (at nearest 0.24/0.96/5.04 ns) and 0.9949/0.9937/0.9925 for NhaA (at 0.1/1/5 ns), versus persistence 0.9338/0.9295/0.9215 and 0.9374/0.9310/0.9249, with lower Brier scores (Supplementary Table S16). As a partial experimental-modality check on 191 DANCE two-cluster conformational pairs (180 with both contact classes; static endpoints, not a time series), the same model achieved AUC 0.948–0.951 versus 0.898 for persistence, with lower Brier scores (Supplementary Table S17); this tests contact-change discrimination across experimental conformers, not temporal forecasting. Panels h–j of Fig. 4 show external contact AUC gains, Brier-score gains and per-chain AUC; panels j–l of Fig. 6 show calibration error, reliability slopes and coverage across these external checks. Full-CA prediction yielded smaller but measurable gains. The horizon-dependent recipe—a local-frame model at h=1, a 6-frame moving average at h=10, and a causal 128-frame linear temporal filter at h=50 trained on R1/R2—reduced RMSD from 1.186, 1.711 and 2.186 Å to 1.087, 1.571 and 1.858 Å at 0.1, 1 and 5 ns. The h=50 filter beat a 16-frame moving average in 30/40 proteins (mean difference 0.061 Å; bootstrap 95% CI 0.018–0.107), in cross-protein splits, and on 13 unseen ATLAS chains (1.646 vs 1.670 Å; 11/13 better than the window, 12/13 better than persistence); on the independent NhaA membrane-protein trajectory (500 ns, 100 ps/frame), it gave 1.026 Å versus 1.052 Å for the 16-frame window and 1.207 Å for persistence (Fig. 4k). A simpler residue-level model improved on persistence by only 0.019 Å at h=50 (2.651 vs 2.670 Å; fixed blend, 2.586 Å; Fig. S1c). Contact-level τ calibration shifted the median predicted/true ratio from 6.99× to 1.15×, but it did not capture full-Cα PCA τ (Spearman −0.509); the output is therefore a contact forecast, not an absolute kinetic rate. Figure 4l shows the corresponding changes for ATLAS 4XO1_A and 1EF1_C, where Cα displacement from frame 800 to t+h increased between h=1 and h=50, predominantly in loops and terminal segments.

**Fig. 4.**
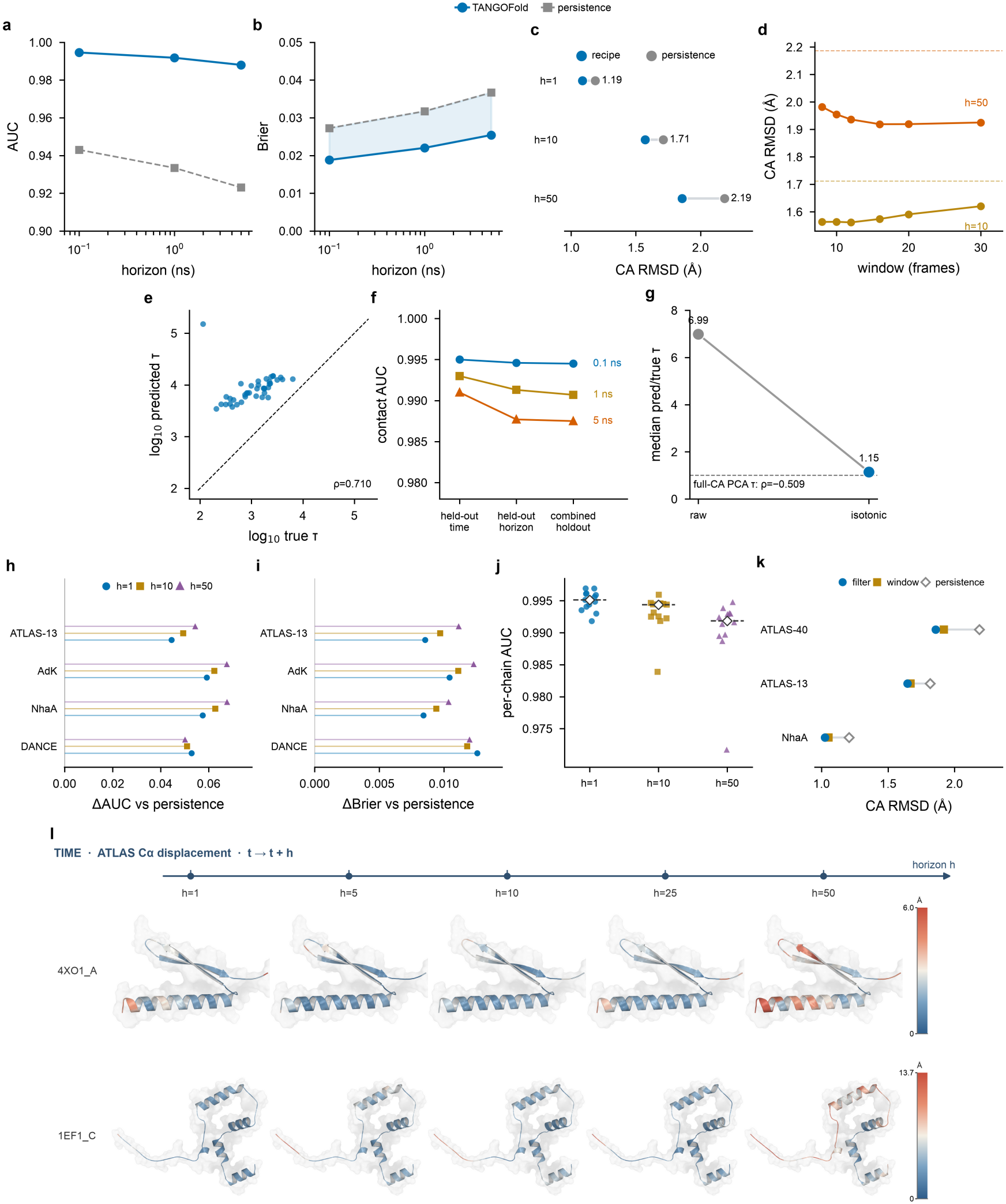
TANGOFold temporal generalization and external contact validation. (a) TANGOFold contact AUC vs horizon; (b) contact Brier vs horizon; (c) TANGOFold full-CA held-out-time recipe (h=50 uses a causal temporal filter); (d) moving-average window baseline; (e) contact-timescale ranking; (f) held-out split summary (0.1/1/5 ns); (g) contact timescale calibration. The residue-level full-CA model comparison is in Supplementary Fig. S1c. Contact-level τ is calibrated/ranked; absolute full-CA kinetics are not claimed. (h) External contact AUC gain over persistence for 13 unseen ATLAS chains, independent-protocol AdK and NhaA trajectories, and 191 DANCE experimental conformational pairs at h=1/10/50; (i) external Brier-score gain; (j) per-chain AUC on the 13 unseen ATLAS chains (dashed lines and white diamonds mark medians); (k) full-CA h=50 causal-filter audit for ATLAS-40, 13 unseen ATLAS chains and NhaA compared with the 16-frame window and persistence; (l) time axis: observed Cα displacement from frame t=800 to t+h (h=1, 5, 10, 25 and 50) for ATLAS 4XO1_A (upper) and 1EF1_C (lower), after Kabsch alignment and mapped on the starting structures (blue-to-red, low-to-high displacement; shared scale per protein, colorbar in Å). Source: Tables S15–S17 and S21.

**Fig. 5.**
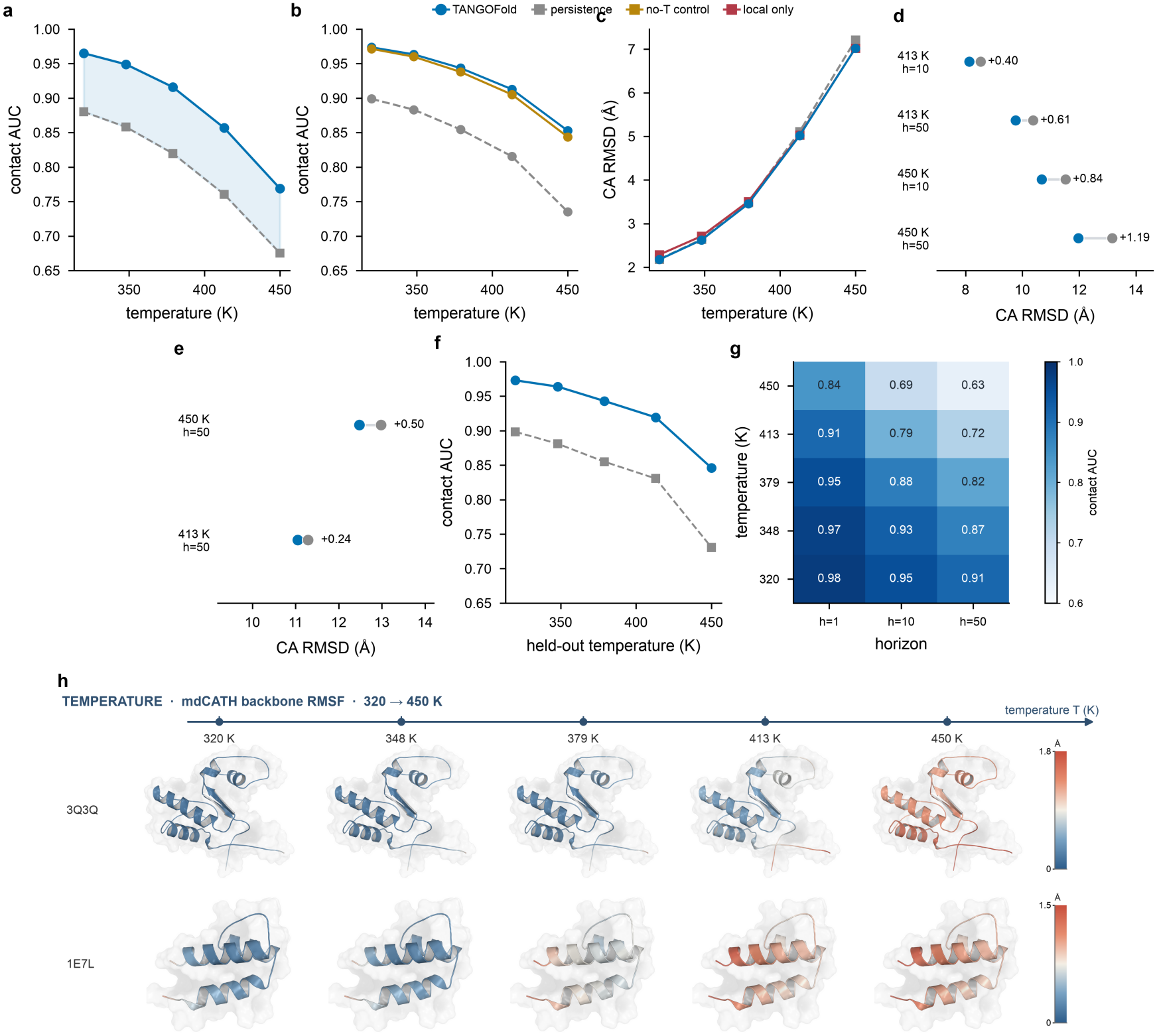
TANGOFold temperature conditioning on mdCATH. (a) Zero-shot contact AUC; (b) held-out replicas; (c) full-CA h=1 soft blend; (d) h10/h50 temperature-adaptive windows; (e) triple-OOD test; (f) leave-one-temperature-out AUC; (g) temperature × horizon AUC. The per-domain model-vs-persistence scatter is in Supplementary Fig. S1d. High-temperature LOTO and triple-OOD are positive; low-T/long-horizon full-CA and T extrapolation remain boundaries. (h) Temperature axis: mdCATH backbone RMSF at 320, 348, 379, 413 and 450 K for 3Q3Q (upper) and 1E7L (lower), averaged over five replicas and mapped on the folded domains (blue-to-red, low-to-high RMSF; shared scale per domain, colorbar in Å).

**Fig. 6.**
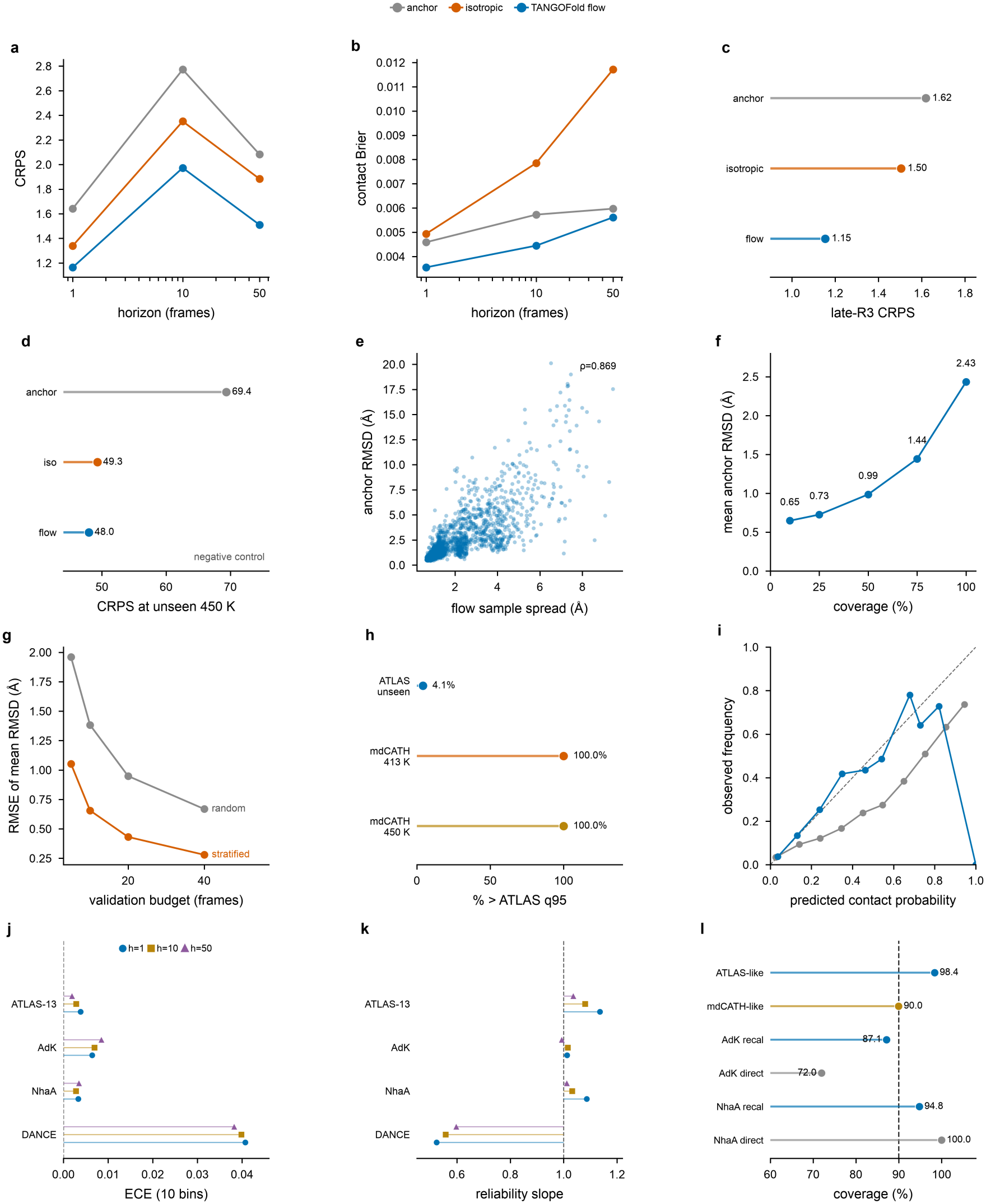
TANGOFold centered flow and label-free reliability. (a) Flow CRPS by horizon; (b) contact Brier; (c) late-R3 rollout; (d) mdCATH T=450 negative control; (e) flow-spread vs error; (f) risk–coverage; (g) active-validation unseen test; (h) domain gate; (i) calibration curve; (j) external contact-validation ECE (10 bins); (k) reliability slope; (l) conformal coverage for domain-conditional ATLAS-like and mdCATH-like calibration, and for time-forward recalibration versus direct ATLAS calibration on AdK and NhaA; dashed line marks 90% nominal coverage. Source: Tables S15–S17, S19 and S20. Flow spread is ATLAS-specific; SMP–ANM disagreement is a cross-modality diagnostic, not a selector.

### TANGOFold temperature conditioning transfers to mdCATH

mdCATH provided a second axis of transfer, comprising 29 domains at 320–450 K. The temperature-conditioned contact model outperformed persistence in all 145 domain–temperature combinations, and inclusion of temperature improved on a same-data no-temperature control (held-out replicas, AUC 0.8736 vs 0.8601; unseen domains at 450 K, 0.8528 vs 0.8405). Performance also remained above persistence under domain cross-validation, leave-one-temperature-out testing (450 K, 0.8459 vs 0.7306) and held-out replicas. At h=1, a temperature-adaptive soft blend outperformed persistence at all five temperatures on held-out replicas. For full-CA displacement, the local-frame model also remained better than persistence in high-temperature leave-one-temperature-out tests at 413 and 450 K, and a triple-OOD split that withheld domains, temperature and horizon retained lower RMSD than persistence at 450 and 413 K h=50 (12.48 vs 12.98 Å; 11.05 vs 11.29 Å). A joint temperature × horizon holdout yielded contact AUC 0.793–0.986 versus 0.696–0.924 for persistence (Fig. 5f,g; Fig. S1d). Figure 5h shows the temperature response for mdCATH 3Q3Q and 1E7L, where mean backbone RMSF increased from 320 to 450 K, from 0.19 to 1.44 Å for 3Q3Q and from 0.30 to 1.07 Å for 1E7L. At low temperature and long horizons, linear, MLP and incremental parameterizations did not outperform persistence for full-Cα RMSD, so temperature extrapolation of coordinates is not claimed.

### A centered conditional flow provides calibrated uncertainty

TANGOFold’s centered conditional flow treats the anchor as a mean and learns the residual distribution around it. On ATLAS, it yielded lower CRPS than the anchor and isotropic controls at h=1, 10 and 50; at h=50 across all 40 chains, CRPS was 1.510 versus 2.082 for the anchor, and 1.154 versus 1.619 on late R3. Domain-wise isotonic calibration reduced ECE from 0.027 to 0.004, and split-conformal 90% sets achieved 90.0% coverage (Fig. 6i). A component-wise baseline and ablation summary is provided in Supplementary Table S14. Flow-sample spread correlated with anchor RMSD and was used to construct the risk–coverage and active-validation curves on ATLAS (Fig. 6e–g). An input-space domain gate flagged 100% of mdCATH 413 and 450 K frames but only 4.1% of unseen ATLAS frames (Fig. 6h). An exploratory context-dispersion score, computed from the local context without flow samples, ranked anchor error across the four mdCATH held-out replicas (Spearman 0.18–0.30; a pairwise variant reached 0.31–0.49) and gave 89.9–90.0% leave-one-replica-out conformal coverage. Using the input-space domain gate to route ATLAS-like queries to a velocity-dispersion calibration gave 98.4% coverage on 13 unseen ATLAS chains (per-chain 91.5–100%), whereas mdCATH-like queries used the pairwise score; these are retrospective calibrations, not part of the main flow model (Fig. 6l; Supplementary Tables S18 and S19). In a time-forward external check on independent AdK and NhaA trajectories, calibrating on early frames and evaluating late frames gave 87.1% and 94.8% coverage, whereas direct ATLAS calibration gave 72.0% on AdK and 100% on NhaA; this is a protocol-shift check, not a prospective experimental test (Fig. 6l; Supplementary Table S20).

Performance degraded outside the training regime. At 450 K and h=50, CRPS remained below the isotropic control (47.97 vs 49.30; anchor 69.38), but contact Brier (0.02744 vs 0.02739) and AUC (0.501) indicated no contact skill. Flow-spread reliability also did not transfer: Spearman correlations were 0.082 on mdCATH 413 K, −0.129 at 450 K and 0.100 in a DANCE proxy. SMP–ANM disagreement, in contrast, replicated across NMR and cryo-EM, but it remained a diagnostic of model disagreement rather than a selector.

### Boundaries of the approach

Several analyses delineate the limits of the approach. SMP–ANM disagreement replicated across four panels (pooled ρ=−0.208; 95% CI −0.295 to −0.117; leave-one-panel-out −0.192 to −0.226). The state-count contrast was descriptive (−0.355 for ≥3-state versus −0.068 for 2-state; p=0.167), and gating on disagreement did not improve on the fixed blend (Fig. 7a,b). Public validation was limited: only two of 28 frozen candidates had testable order-parameter data, and neither provided prospective confirmation (Fig. 7c). The low-identity default remains the fixed blend; the adapter mainly benefits family transfer, and no cryo-EM-trained adapter outperforms the blend externally (Fig. 7d).

**Fig. 7.**
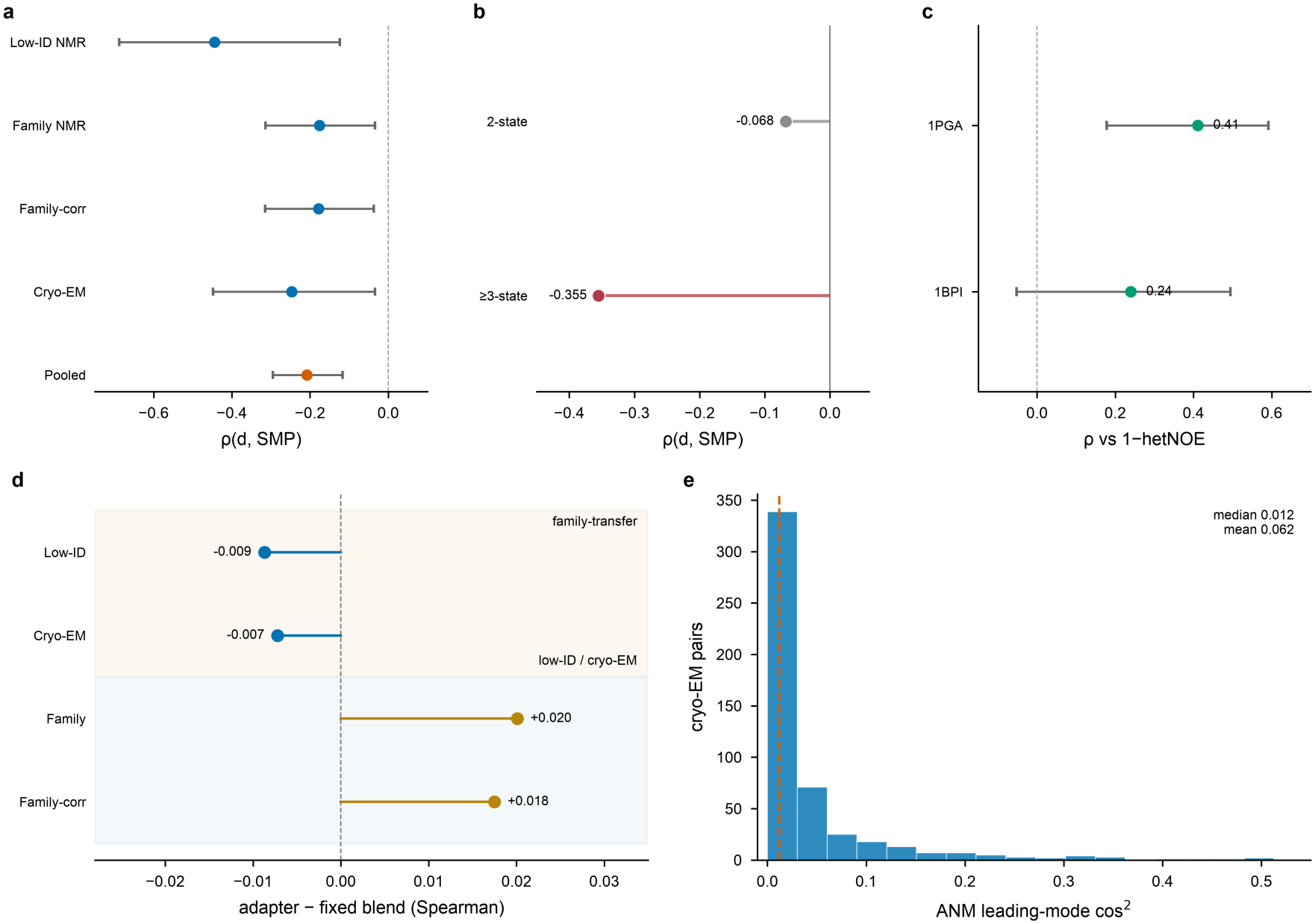
Boundaries of the approach. (a) Disagreement–error reliability forest; (b) state-count strata; (c) public NMR checks; (d) adapter − fixed-blend difference; (e) full-CA direction cos² distribution on the cryo-EM panel. Public-data testability and the exploratory CPMG/Rex classifier are in Supplementary Fig. S2a,b. Retrospective public checks are not confirmatory.

Full-CA direction is weak. On cryo-EM pairs, ANM slow-mode cos² averaged 0.0624 versus 0.0072 for a rotation null, but the median was 0.012 and only 7% of pairs exceeded 0.25; SMP direction averaged 0.0292 (Fig. 7e). An exploratory CPMG/Rex ensemble classifier reached AUC 0.644–0.689 (Fig. S2b) and is best interpreted as a negative or exploratory result. Retraining adapters on the cryo-EM panel improved protein-grouped cryo-EM cross-validation internally (best adapter 0.4437 versus fixed blend 0.4456) but did not transfer. Supported applications are therefore limited to contact-level temporal and temperature transfer, calibrated uncertainty within ATLAS, and bounded static-prior transfer across experiments; full-CA direction, high-amplitude deformation, temperature extrapolation and absolute kinetics remain unsupported.

## Discussion

The separation between the static prior and the conditional layer is useful mainly because the two components carry different parts of the result. Earlier flexibility models already account for much of the equilibrium variation in mobility and covariance ^15,17–19^, and TANGOFold does not replace them. Here, SMP transfers broadly across external ensembles, while the contact model carries most of the temporal and temperature performance; full-CA gains are smaller and depend on horizon. For a failed prediction, the separation shows whether the prior or the conditional layer is responsible. TANGOFold can therefore be viewed as a baseline for structure-conditioned dynamics of folded proteins that can be evaluated without long trajectories, rather than as a general dynamics generator.

Structure prediction supplies a folded conformation, but does not specify how contacts or coordinates change over time or temperature. TANGOFold treats that conformation as an anchor and asks what it already implies about future contacts and local displacements at a stated horizon and temperature. Flow matching provides the residual uncertainty model ^28^, while the conditional layer operates on local frames and an ANM tangent space. Because these components remain separate, external transfer, temporal and temperature skill, and calibration can be examined on their own, and each component can be tested or replaced independently. As a baseline, the model allows a user to obtain a bounded forecast from one structure, identify queries outside the training regime, and judge when additional simulation or experiment is warranted.

Several related computational settings address different questions. Co-translational folding models describe nascent-chain emergence from chain length, translation schedule and confinement. Environment-explicit simulations include solvent, ions, membranes and periodic cells, whereas equilibrium generators sample conformations without a horizon, kinetic models estimate absolute rates, and docking or drug-design methods optimize poses or ligands. TANGOFold starts from a folded structure and predicts a local displacement for a specified horizon and temperature. It does not model translation, ribosomal confinement, solvent or membrane fields, equilibrium ensembles, absolute kinetics or ligand binding, and these settings were not evaluated here. Recent generative and flow-matching approaches ^29–34^ and allosteric-dynamics studies ^35–39^ likewise focus on ensemble sampling or sequence-to-structure generation rather than horizon- and temperature-conditioned displacement from one structure; comparison with them is therefore framed as a conditional forecast, not as an ensemble generator.

Methodologically, the model draws on NMR relaxation analyses of multi-timescale motion ^40,41^, normal-mode and coarse-grained descriptions of flexibility ^42–44^, enhanced-sampling and molecular-dynamics studies of folding and allostery ^45–49^, and work on coevolution, side-chain entropy, generative ensembles and allosteric NMR ^50–55^. Cryo-EM heterogeneity analyses ^56–59^, protein language models ^60^, conformational-selection frameworks ^61,62^, temperature-adaptation studies ^63^, AlphaFold-Multimer analyses of disordered regions ^64^, intrinsically disordered ensemble resources and force-field comparisons ^65–68^, Markov state models ^69^ and diffusion-based structure generators ^70^ provide related tools and datasets. These studies address distinct targets; they were not designed as calibrated, horizon- and temperature-conditioned forecasts from a single structure.

The external tests also define when SMP should not be used alone. SMP/ANM blending is a stronger default than SMP alone on low-identity ensembles, and SMP–ANM disagreement is a useful diagnostic, not a selector. The residual adapter helps family-transfer proteins and transfers only partly to cryo-EM; it does not improve low-identity targets. Full-CA direction, high-amplitude deformation, temperature extrapolation and absolute kinetics remain unsupported. These quantities require trajectories, experiments or a different model class.

The evaluation is limited in several ways. ATLAS covers 40 proteins and three replicas, and mdCATH 29 domains after quality control. The external NMR comparison is retrospective, not a blind prospective test, and the frozen candidate predictions have not been tested prospectively. Both the static and contact models rely on relatively simple features and could likely be improved. Stronger tests will require new measurements on held-out proteins, additional force fields and temperatures, and head-to-head comparison with end-to-end trajectory generators on the same splits. Within this scope, TANGOFold provides a baseline for structure-conditioned dynamics and a reliability signal that can be computed without labels.

## Methods

### Data and evaluation design

#### NMR214

The static prior was trained and evaluated on 214 NMR-derived protein groups (209–214 proteins depending on pair filtering), comprising 24,451 residue–pair observations of dynamics-derived residue profiles. Each example is a protein structure with a target residue or pair dynamics profile. We evaluated three splits: random, protein-cluster (homologs assigned to the same fold) and cluster-shifted (test clusters displaced from training clusters). All splits use the same features and target definition; only group assignment differs.

#### External NMR validation

RelaxDB entries with NOE-derived residue dynamics were compared with SMP predictions. After removing entries overlapping NMR214 training clusters, 90 entries (84 non-overlapping clusters) remained. For each entry, we computed the within-protein Pearson correlation between predicted residue mobility and experimental NOE-derived dynamics. The expected sign is negative because predicted mobility is compared with experimental order; a negative mean therefore indicates correct ranking. Each entry was assigned its maximum sequence identity to any NMR214 protein, and correlations were stratified by identity (<30%, 30–50%, ≥50%). BMRB entries with S^2^ or NOE observations were matched to structures, yielding 20 proteins and 129 residue pairs (60 S^2^ pairs from 13 proteins; 69 NOE pairs from 15 proteins). For each protein we computed the within-protein Pearson correlation per observable and averaged across proteins; the combined value pools S^2^ and NOE pairs. BMRB was used only for external evaluation; no BMRB labels were used to fit SMP.

#### ATLAS

We used ATLAS trajectories for 40 proteins with three independent replicas (R1–R3). Contact transitions were generated from Cα coordinates at 100 ps stride (10 frames per ns). For five-fold protein cross-validation, folds were defined by protein identity. For the held-out-time split, training used frames from R1/R2 with frame index <500 and test used R3 frames with frame index ≥800. Horizons h=1, 10 and 50 frames correspond to 0.1, 1 and 5 ns.

#### mdCATH

We used 29 mdCATH domains simulated at 320, 348, 379, 413 and 450 K in five replicas. Six incomplete or corrupted archives were excluded before analysis; each included domain has a valid HDF5 trajectory. Training and validation used the first replica (rep0) unless stated; replica-generalization tests used replicas 1–4, never seen during training. For leave-one-temperature-out analysis, all five temperatures of rep0 were used for training except the held-out temperature.

### Static structure-derived mobility prior (SMP)

The SMP feature vector combines three blocks: (i) sequence/contact features derived from the structure, including contact counts and sequence separation; (ii) residue-level structure-derived contact-pattern descriptors; and (iii) graphlet-degree-vector descriptors computed on the residue contact graph, summarizing local graph topology around each residue. The full feature vector concatenates the three blocks. Feature scaling was fitted on training folds only. Predictions used a regularized regression model (ridge/linear stack), with hyperparameters selected on training folds; the same pipeline was used for random, protein-cluster and cluster-shifted splits.

Feature-block ablation trained separate models using the sequence/contact block, the contact-pattern block, the graphlet block and their pairwise and full combinations under cluster five-fold cross-validation. Permutation importance was computed on the full model using the same target and folds, so differences are attributable to feature blocks.

For residue-pair covariance, an anisotropic network model (ANM) covariance matrix was computed from the structure using spring constant 1 and cutoff 10 Å. The ANM covariance was converted to a correlation-like matrix and evaluated by mean per-group Pearson correlation. We tested power p in {0, 1, 2}, exponential decay 5, radius 12/p=1 and radius 8/p=0. A geometry-only Ridge model used pairwise geometric features without graphlet descriptors. We formed a convex blend of ANM p=2 and geometry Ridge predictions at weights 0.5, 0.75 and 0.85; weight 0.75 was selected on validation folds. External priors (DynaProt and BackFlip) were used as fixed baselines and combined with SMP+ANM by a stacking model.

### TANGOFold: tangent-space conditional displacement model

#### Residue-pair contact prediction

For each snapshot, Cα coordinates were centered at the protein centroid. Cα pairs with sequence separation ≥6 and reference distance <12 Å were selected; when more than 400 pairs were available, 400 were sampled with a fixed seed. For pair (i, j) and horizon h, the feature vector was φ_ij_(t, h, T) = (c_t_, d_t_, d_0_, d_0_ − d_t_, s_ij_, c_0_, l_i_, l_j_, T/450, c_t_T/450, d_t_T/450, h/50), where c_t_ = 1 if d_t_ < 8 Å, d_t_ is the current Cα distance, d_0_ is the reference distance, s_ij_ is sequence separation/100, c_0_ is the reference contact indicator, and l_i_ and l_j_ are local contact counts normalized by 10. The target was y_ij_(t, h) = 1 if d_t+h_ < 8 Å. A shared HistGradientBoosting classifier (100 iterations, learning rate 0.08, 31 leaves, fixed seed) was trained across all protein, pair and horizon examples. The same-data no-temperature control used the same features without temperature-dependent terms; the ATLAS-40 model used the same contact features trained on ATLAS-40 only. For leave-one-horizon-out analysis, all rows at the target horizon were removed from training in each protein fold and the held-out horizon was predicted from the remaining two horizons.

#### External contact validation and calibration

The ATLAS-40 contact model was evaluated without refitting on 13 unseen ATLAS chains, on two independent MD trajectories (AdK and NhaA; MDAnalysisData) and on 191 DANCE two-cluster conformational pairs. AdK uses 240 ps frames and horizons mapped to the nearest physical frames (0.24, 0.96 and 5.04 ns); NhaA uses 100 ps frames at 0.1, 1 and 5 ns; DANCE uses static state-A features and state-B contacts at h=1/10/50 and is not a time series. For each set we report ROC–AUC, Brier score, expected calibration error over ten equal-width probability bins, and the logistic reliability slope fitted to logit-transformed predictions. Confidence intervals use chain-cluster resampling (13 ATLAS chains, 2,000 resamples), frame-block resampling (200 resamples; AdK and NhaA), or pair-level resampling (1,000 resamples; DANCE). Time-forward uncertainty calibration fitted the linear error model and 90% residual quantile on early frames (t < 1000) and evaluated late frames (t ≥ 1500) of AdK and NhaA.

#### Full-CA displacement prediction

The target is the future Cα displacement relative to the current structure, C(t+h) − C(t), parameterized in the local tangent frame. Coordinates were predicted from static/ANM features and temperature; we evaluated mean Cα RMSD after Kabsch alignment. The full-CA temperature model used 48 temperature-augmented features and five-fold domain cross-validation; an α sweep (0.1–1.0) tested regularized blending with the static/persistence prediction. A 10-epoch MLP replaced the linear head on the same features, and an incremental model predicted C(t+h) − C(t) directly instead of absolute C(t+h).

#### Horizon-conditioned recipe, temperature blend and timescale

For full-CA h=1 local-frame prediction, each Cα snapshot and its neighbours define an orthonormal local frame F_i_; the model predicts the one-frame local displacement in this frame from current local displacement, local velocity, static residue features, temperature and temperature interactions using ridge regression. For h=10, the prediction is a moving average over the last 6 frames; for h=50, a causal linear temporal filter over the last 128 Cα frames was trained on R1/R2 frames by ridge regression (shared temporal weights across coordinates) and then applied to late R3. Window and filter choices were fixed using R1/R2 only, not R3. For mdCATH h=1, the temperature-adaptive soft blend uses λ(T) = clip((T − 300)/150, 0, 1) and P = λP_local_ + (1 − λ)P_persist_, evaluated on replicas 1–4 not used for fitting. For mdCATH h=10 and h=50, moving-average windows were selected per temperature from rep0 and evaluated on held-out replicas. Contact-level τ calibration used leave-one-protein-out isotonic regression of true τ on predicted τ; the full-CA boundary uses integrated autocorrelation time of CA PCα coordinates (top 10 variance-weighted principal components) and compares it with contact τ and leave-one-protein-out supervised baselines. On NhaA, per-residue displacement direction was evaluated by the cosine between predicted and observed Kabsch-aligned displacement, and a velocity-extrapolation grid added α(C(t) − C(t − k)) for α from 0 to 1 and k in {1, 5, 10, 20}.

#### Centered conditional flow

A centered conditional flow (flow-matching formulation) was fitted on top of an anchor structure. The anchor was the current structure or reference prediction; the flow modelled residual displacements r conditional on anchor context. Centering removes the mean residual so that anchor mean RMSD is preserved (ATLAS-28 h=1: 1.600 Å; ATLAS-40 h=10: 2.857 Å). An isotropic Gaussian residual was used as a variance-only control. We evaluated CRPS (continuous ranked probability score), contact Brier score, contact AUC and mean RMSD. Recursive rollouts applied the h=1 model stepwise for 10 steps and compared point RMSD and contact Brier against persistence and the anchor control. Contact probabilities were calibrated by domain-wise isotonic regression and evaluated by expected calibration error; split-conformal 90% sets were formed on the held-out calibration/test split.

### Baselines and metrics

Persistence predicts the current contact state or current Cα coordinates for horizon h. Structure-independent static or mean controls predict a constant or static model prediction. A per-protein logistic autoregressive baseline was fitted on early frames and evaluated on the same held-out split as the shared model; local velocity extrapolation was used as a full-CA baseline where reported. Contact performance was measured by ROC–AUC and Brier score. Full-CA performance was measured by mean Cα RMSD after Kabsch alignment. Timescale ranking was measured by Spearman correlation between predicted and observed residue-pair timescales on a log scale; this is treated as contact-level ranking only. External NMR performance was measured by mean within-protein Pearson correlation. Paired comparisons used bootstrap confidence intervals and sign tests unless otherwise stated.

### CPMG/Rex exploratory analyses

CPMG R_2,eff_ profiles were parsed per protein and field strength. Ensemble-based exchange classifiers used residue-level static features and Dyna-1 predictions ^19^ to classify residues with non-zero Rex. Continuous Luz–Meiboom fits were attempted but failed because of mismatched residue indexing and boundary-hitting parameters; those fits are not used for quantitative claims. For direct CPMG analysis we report only the weak rank correlation with Dyna-1 predictions as a negative or exploratory result.

### Reproducibility and software

All analyses were scripted with frozen JSON outputs. The submission supplement contains the supplementary figures and tables, and the full per-run audit tables are available in the project repository. The analysis environment used Python with numpy, scikit-learn, h5py and matplotlib; trajectory-dependent and generative-flow analyses used dedicated Python environments. Random seeds and split definitions were fixed in each script.

## Data/code availability

Source result files, frozen JSON outputs and analysis scripts are available in the project repository. Figure-generation scripts, summary source data and structure-case inputs are provided with the manuscript package. RelaxDB is available at https://huggingface.co/datasets/gelnesr/RelaxDB. The AdK and NhaA equilibrium trajectories are from MDAnalysisData (figshare doi:10.6084/m9.figshare.5108170.v1 and 10.6084/m9.figshare.7185203.v2; CC-BY 4.0); DANCE pairs derive from the public DANCE resource and the low-identity panel from PED.

## Acknowledgment

### Funding

The authors acknowledge the assistance of Core Research Facilities of Southern University of Science and Technology (SUSTech). This work was supported, in part, by the National Natural Science Foundation of China Grants (82630073, 82561160166), the Shenzhen Medical Research Fund (B2602016), the National Natural Science Foundation of China Grants (82372476 and 825B2074), the National Key R&D Program of China (2024YFA0919200), Noncommunicable Chronic Diseases-National Science and Technology Major Project (2025ZD0550400).

### Author contributions

Conceptualization: GM. Data curation: GM. Formal analysis: GM. Funding acquisition: GM, HC. Investigation: GM, HC. Methodology: GM. Project administration: GM, HC. Resources: GM. Software: GM. Supervision: HC. Validation: GM. Visualization: GM. Writing - original draft: GM. Writing - review & editing: GM, HC.

