## Supplement fig and table for "TANGOFold: a tangent-space conditional displacement model for protein dynamics across time, temperature and experiment"

### TANGOFold — Supplementary Information

**NCS seven-main-figure version.** This supplement accompanies the seven-main-figure manuscript (main Figs. 1–7).

This document combines five Supplementary Figures and twenty-one Supplementary Tables in one file for submission review. The figures are native Matplotlib panels; full per-run audit tables and source JSONs remain in the project source-data archive.

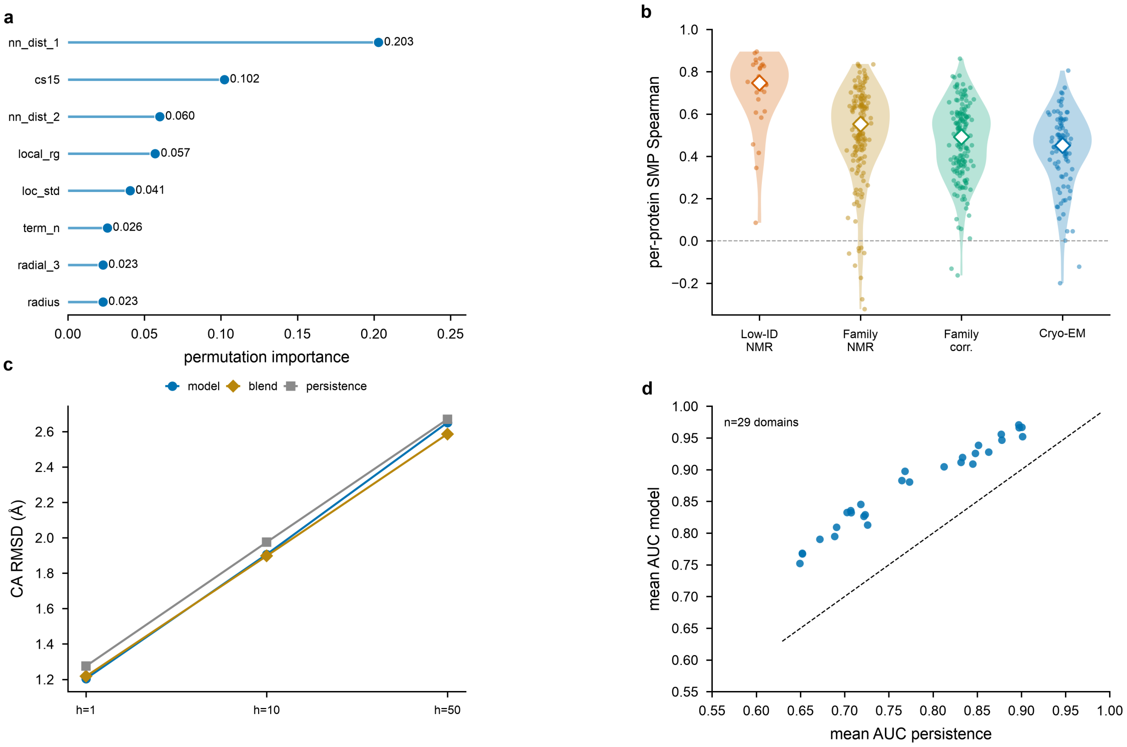


**Supplementary Fig. S1. Supporting static, per-protein and residue-level analyses moved from main figures.**

(a) SMP permutation feature importance (moved from Fig. 2); (b) per-protein SMP distributions across the four external panels (moved from Fig. 3); (c) residue-level full-CA model vs blend/persistence (moved from Fig. 4); (d) per-domain mdCATH model vs persistence scatter (moved from Fig. 5).

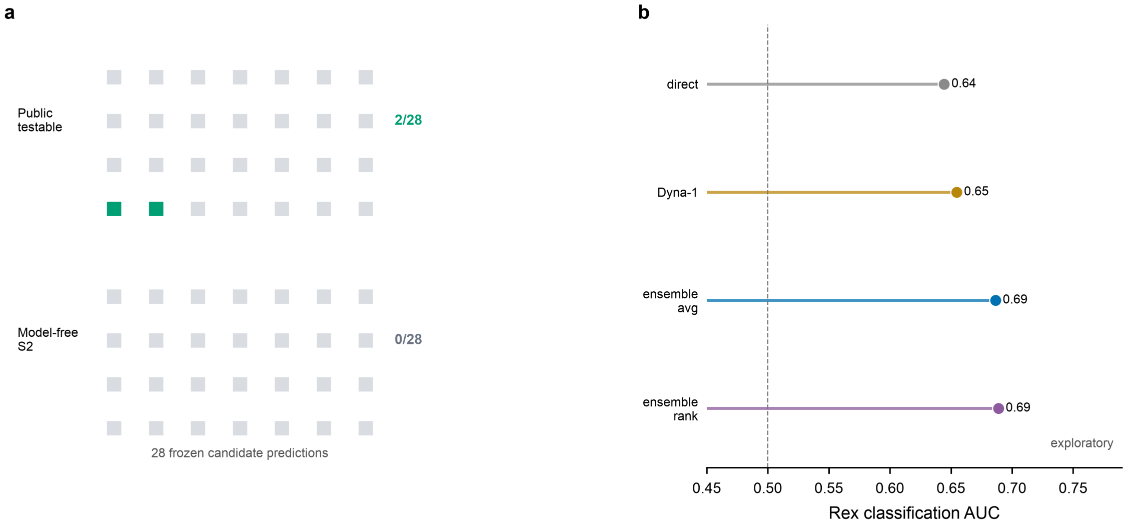


**Supplementary Fig. S2. Exploratory and public-data testability analyses.**

(a) Public-data testability of the 28 frozen candidates (2/28 testable; 0/28 model-free S2); (b) exploratory ensemble CPMG/Rex classification AUC (direct, direct CPMG/Rex; Dyna-1, static predictor; avg/rank, ensemble aggregations). Both panels were moved from an earlier main-figure version.

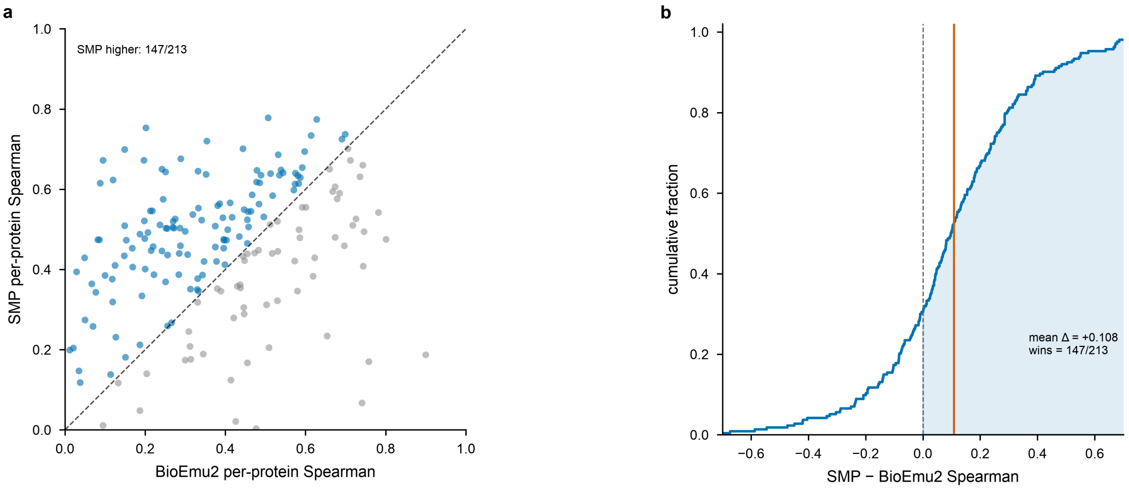


**Supplementary Fig. S3. SMP versus BioEmu2 on 213 DANCE pairs.**

(a) Per-protein Spearman correlation for SMP and official BioEmu2; dashed line is $y=x$. (b) Empirical cumulative distribution of paired differences (SMP − BioEmu2); orange line is the mean (+0.108); SMP is higher in 147/213 pairs. Source: BioEmu2 benchmark.

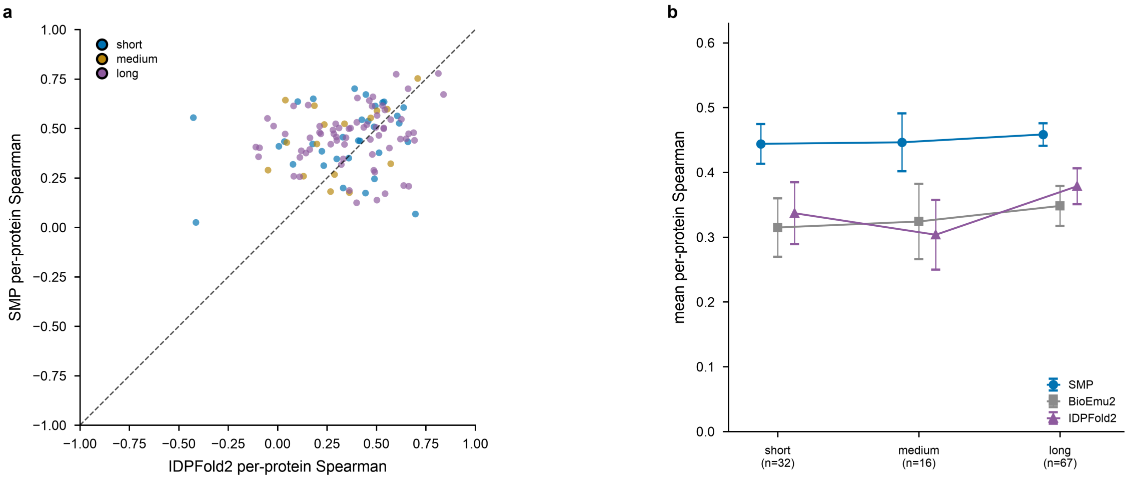


**Supplementary Fig. S4. SMP, IDPFold2 and BioEmu2 on the 115-pair DANCE pilot.**

(a) Per-protein Spearman correlation for SMP and IDPFold2, coloured by length stratum; dashed line is $y=x$. (b) Mean per-protein Spearman by length stratum with s.e.m. for SMP, BioEmu2 and IDPFold2. Source: IDPFold2 pilot.

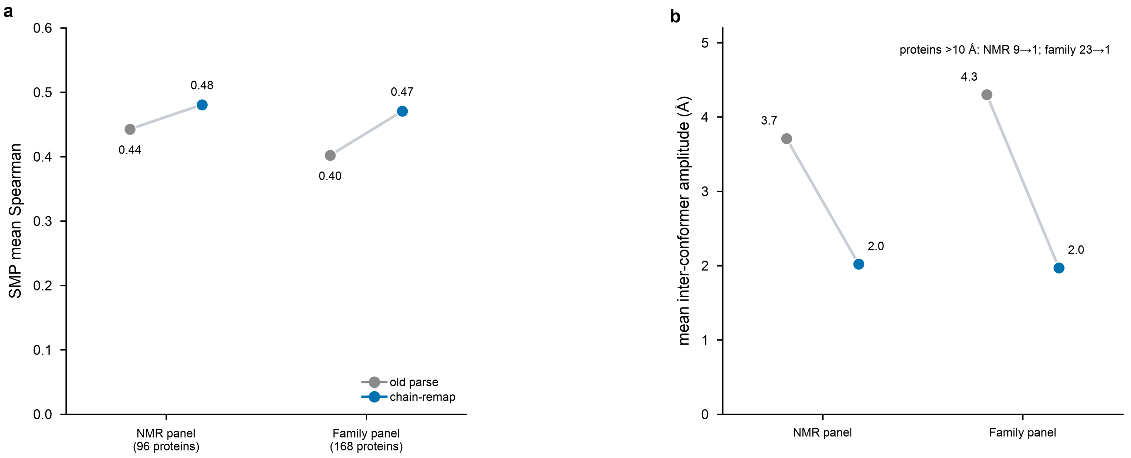


**Supplementary Fig. S5. Chain-remap correction of the NMR multi-conformer and family-transfer panels.**

(a) SMP mean Spearman before and after UniProt-to-PDB chain remap; (b) mean inter-conformer amplitude; annotations give the number of proteins >10 Å before and after. Source: Tables S9–S10.

**Supplementary Table S1. Datasets and evaluation splits**

| Dataset/split | Proteins/domains | Size | Purpose |
| --- | --- | --- | --- |
| NMR214-derived groups | 214 groups / 209–214 proteins | 24,451 residue-pair observations | Static SMP training/evaluation |
| RelaxDB NOE | 90 entries (84 clusters) | 90 profiles | External NMR validation |
| BMRB S2/NOE | 20 proteins | 129 pairs (S2 60 / NOE 69) | External NMR validation |
| ATLAS-40 | 40 proteins | contact + full-CA | Temporal held-out |

| | | | |
|---|---|---|---|
| | | trajectories | protein/time |
| mdCATH-29 | 29 domains × 5 temperatures | 145 temperature-domain combinations | Zero-shot, CV, LOTO, replicas |

#### Supplementary Table S2. Static model performance and ablations

| Setting | Pooled Pearson | Within-group Pearson |
|---|---|---|
| SMP random | 0.796 | 0.846 |
| SMP cluster | 0.792 | 0.846 |
| SMP shifted cluster | 0.793 | 0.845 |

#### feature-block feature-block ablation (cluster 5-fold)

| Features | Pooled Pearson | Within-group Pearson |
|---|---|---|
| x | 0.754 | 0.786 |
| pc | 0.754 | 0.820 |
| gdv | 0.771 | 0.824 |
| x_pc | 0.784 | 0.839 |
| x_gdv | 0.789 | 0.837 |
| pc_gdv | 0.779 | 0.836 |
| all | 0.792 | 0.846 |

#### ANM / geometry DCCM (mean per-group Pearson)

| Model | Mean Pearson |
|---|---|
| rc10_p0 | 0.680 |
| rc10_p1 | 0.686 |
| rc10_p2 | 0.692 |
| rc10_exp5 | 0.688 |
| rc12_p1 | 0.688 |
| rc8_p0 | 0.646 |
| geom Ridge | 0.610 |
| ANM p2 + geom 0.5 | 0.697 |
| ANM p2 + geom 0.75 | 0.704 |
| ANM p2 + geom 0.85 | 0.702 |

#### External prior stack

| Model | Pooled Pearson | Within-group Pearson |
|---|---|---|
| SMP+ANM+DynaProt+BackFlip | 0.848 | 0.866 |

#### Supplementary Table S3. ATLAS temporal evaluation

| Split / horizon | Model AUC | Model Brier | Persistence Brier | Baseline AUC |
|---|---|---|---|---|
| Contact 5-fold protein CV h=1 | 0.9946 | 0.01881 | 0.02725 | — |
| Contact 5-fold protein CV h=10 | 0.9918 | 0.02202 | 0.03174 | — |
| Contact 5-fold | 0.9880 | 0.02543 | 0.03668 | — |

| | | | | |
|---|---|---|---|---|
| protein CV h=50 | | | | |
| Contact held-out time (40) h=1 | 0.99506 | 0.018095 | 0.026304 | DMD 0.99456 / 0.018762 |
| Contact held-out time (40) h=10 | 0.99280 | 0.021140 | 0.030975 | DMD 0.99178 / 0.021378 |
| Contact held-out time (40) h=50 | 0.99065 | 0.023533 | 0.034645 | DMD 0.98890 / 0.023592 |

##### Full-CA mean RMSD (Å) on ATLAS-40

| Split / horizon | Model | Persistence | Model better |
|---|---|---|---|
| Held-out protein h=1 | 1.217 | 1.275 | 39/40 |
| Held-out protein h=10 | 1.897 | 1.975 | 32–39/40 |
| Held-out protein h=50 | 2.586 | 2.670 | 32–39/40 |
| Held-out time h=1 | 1.126 | 1.186 | — |
| Held-out time h=10 | 1.644 | 1.711 | — |
| Held-out time h=50 | 2.120 | 2.186 | — |

**Timescale ranking**: predicted residue-pair timescale log-scatter Spearman $\rho$ = **0.710** (contact-level).

#### Supplementary Table S4. mdCATH temperature-conditioned contact model

Zero-shot ATLAS-40 contact model across 29 domains: **145/145** temperature × horizon combinations improved over persistence.

**5-fold domain CV: 5-fold domain CV (20 domains, rep0)**

| T (K) | Temp AUC | no-temp AUC | persist AUC | Temp Brier | persist Brier |
|---|---|---|---|---|---|
| 320 | 0.9681 | 0.9676 | 0.8915 | 0.0382 | 0.0532 |
| 348 | 0.9607 | 0.9609 | 0.8795 | 0.0390 | 0.0559 |
| 379 | 0.9340 | 0.9345 | 0.8471 | 0.0471 | 0.0687 |
| 413 | 0.9049 | 0.9042 | 0.8136 | 0.0443 | 0.0670 |
| 450 | 0.8406 | 0.8393 | 0.7296 | 0.0444 | 0.0679 |

**held-out replicas: held-out replicas 1–4 (16 train / 4 test domains)** — overall AUC temp 0.8736 / no-temp 0.8601 / persist 0.7254.

**unseen domains + replicas: unseen domains + replicas (20 train / 5 unseen domains)** — overall AUC temp 0.9538 / no-temp 0.9500 / persist 0.8642.

| T (K) | Temp AUC | no-temp AUC | persist AUC | Temp Brier | persist Brier |
|---|---|---|---|---|---|
| 320 | 0.9772 | 0.9760 | 0.9029 | 0.0369 | 0.0520 |
| 348 | 0.9721 | 0.9700 | 0.8965 | 0.0394 | 0.0554 |
| 379 | 0.9569 | 0.9537 | 0.8693 | 0.0459 | 0.0665 |
| 413 | 0.9280 | 0.9211 | 0.8310 | 0.0482 | 0.0709 |
| 450 | 0.8528 | 0.8405 | 0.7197 | 0.0383 | 0.0640 |

**leave-one-temperature-out: leave-one-temperature-out (29 domains rep0)**

| Held-out T (K) | Model AUC | Persist AUC | Model Brier | Persist Brier | n test |
| --- | --- | --- | --- | --- | --- |
| 320 | 0.9729 | 0.8983 | 0.0378 | 0.0529 | 973029 |
| 348 | 0.9639 | 0.8810 | 0.0405 | 0.0587 | 963834 |
| 379 | 0.9430 | 0.8549 | 0.0463 | 0.0677 | 908388 |
| 413 | 0.9193 | 0.8306 | 0.0458 | 0.0685 | 958995 |
| 450 | 0.8459 | 0.7306 | 0.0421 | 0.0661 | 945420 |

#### all domains + replicas: all 29 domains, train rep0, test replicas 1–4

| T (K) | Temp AUC | no-temp AUC | persist AUC | Temp Brier | no-temp Brier | persist Brier | n test |
| --- | --- | --- | --- | --- | --- | --- | --- |
| 320 | 0.9736 | 0.9714 | 0.8989 | 0.0361 | 0.0366 | 0.0515 | 3885237 |
| 348 | 0.9634 | 0.9600 | 0.8832 | 0.0400 | 0.0406 | 0.0578 | 3901332 |
| 379 | 0.9435 | 0.9379 | 0.8545 | 0.0453 | 0.0463 | 0.0669 | 3851379 |
| 413 | 0.9128 | 0.9052 | 0.8156 | 0.0461 | 0.0472 | 0.0703 | 3886788 |
| 450 | 0.8528 | 0.8438 | 0.7352 | 0.0421 | 0.0433 | 0.0688 | 3818511 |

#### Supplementary Table S5. External experimental validation

| Dataset / observable | Proteins / pairs | Mean within-protein r |
| --- | --- | --- |
| RelaxDB NOE | 90 entries / 84 clusters | −0.561 (median −0.6285; 97.8% negative) |
| RelaxDB identity <30% | 74 entries | −0.548 |
| BMRB S2 | 13 proteins / 60 pairs | −0.398 |
| BMRB NOE | 15 proteins / 69 pairs | −0.464 |
| BMRB combined | 20 proteins / 129 pairs | −0.433 |
| 31-protein combined | 31 proteins | −0.501 |

#### Supplementary Table S6. Negative controls and boundaries

| Probe | Result | Boundary |
| --- | --- | --- |
| Full-CA temperature linear (full-CA temperature linear) | Low-T long-horizon worse than persistence | No coordinate-level temperature extrapolation claim |
| Full-CA temperature MLP (full-CA temperature MLP) | h1 320 K 7.476 vs persist 2.134 Å | MLP not viable for full-CA |
| Full-CA incremental (full-CA incremental) | h10/h50 low-T not better than persistence | Incremental parameterization does not fix |
| CPMG/Rex direct | CPMG/Rex direct LOOCV 0.644; CPMG/Rex ensemble ensemble 0.686; CPMG/Rex ChemEx 0.228 | Weak; no quantitative Rex claim |
| Fig6 ChemEx Rex | weak correlation | No formal Rex fit claim |
| mBMRB external proxy (mBMRB proxy) | 0.4501 | Below usable external missing-assignment proxy |

#### Supplementary Table S7. Full-CA horizon-conditioned hybrid

Local-frame SE(3) residual Ridge (base=last-3-frame average) vs last-3-frame average (avg3) and persistence; h=1 local-frame, h=10/50 avg3 is the horizon-conditioned recipe.

##### ATLAS-40 held-out time (train early R1/R2, test late R3; ATLAS held-out time)

| h (frames) | Local-frame model | avg3 | Persistence |
| --- | --- | --- | --- |
| 1 | 1.087 | 1.119 | 1.186 |
| 10 | 1.595 | 1.597 | 1.711 |
| 50 | 2.094 | 2.069 | 2.186 |

##### ATLAS-40 5-fold protein CV (ATLAS 5-fold CV)

| h (frames) | Local-frame model | avg3 | Persistence |
| --- | --- | --- | --- |
| 1 | 1.169 | 1.210 | 1.261 |
| 10 | 1.833 | 1.826 | 1.954 |
| 50 | 2.560 | 2.539 | 2.668 |

##### mdCATH-29 local-frame vs avg3 (5-fold domain CV; mdCATH local-frame CV; RMSD Å)

| T (K) | h1 model | h1 avg3 | h10 model | h10 avg3 | h50 model | h50 avg3 |
| --- | --- | --- | --- | --- | --- | --- |
| 320 | 2.195 | 2.311 | 4.061 | 3.293 | 5.097 | 4.274 |
| 348 | 2.636 | 2.835 | 4.781 | 4.150 | 6.089 | 5.446 |
| 379 | 3.539 | 3.878 | 6.169 | 5.729 | 7.568 | 7.153 |
| 413 | 4.914 | 5.345 | 8.169 | 7.847 | 9.763 | 9.423 |
| 450 | 7.132 | 7.628 | 11.036 | 10.831 | 12.694 | 12.393 |

#### Supplementary Table S8. External model baselines vs experiment

##### SPINDLE: 18 BMRB/RelaxDB paired proteins (SPINDLE 18-protein set)

| Comparison | n | Mean r | Fraction positive |
| --- | --- | --- | --- |
| SPINDLE S2 vs experimental NOE | 18 | 0.794 | 1.00 |
| SPINDLE S2 vs GeoDSSOP S2 | 18 | 0.625 | 1.00 |
| SPINDLE S2 vs NMR-motion target | 18 | -0.465 | 0.06 |
| SPINDLE S2 vs ANM RMSF | 18 | -0.428 | 0.00 |
| SPINDLE S2 vs BackFlip RMSF | 18 | -0.548 | 0.00 |
| SPINDLE S2 vs DynaProt RMSF | 18 | -0.582 | 0.00 |

##### BioEmu2-MLX: 4 RelaxDB proteins (BioEmu2-MLX 4-protein set; RMSF vs experimental NOE and SPINDLE S2)

| Protein | n | NOE Pearson | NOE Spearman | SPINDLE S2 Pearson | SPINDLE S2 Spearman |
| --- | --- | --- | --- | --- | --- |
| ACBP | 86 | -0.311 | -0.295 | -0.331 | -0.505 |
| BARSTAR | 89 | -0.079 | -0.025 | -0.210 | -0.083 |
| HMG1A | 83 | -0.890 | -0.721 | -0.615 | -0.568 |

**SPINDLE batch coverage (SPINDLE batch coverage)**: 36 RelaxDB 600 MHz candidates; 35 batch runs + ubiquitin 6470 completed separately; all successful; $S^2$ mean 0.704 (0.590–0.894); $R_{ex}$ mean 0.795; $\tau_c$ mean 7.13 ns (range 2.98–13.13); $S^2$ Amb=Good mean 0.752.

#### Supplementary Table S9. UniProt→PDB chain-remap salvage of the NMR multi-conformer and amplitude-cue panels

| Quantity | Old old parse (92/56) | Corrected chain-remap (96/55) |
| --- | --- | --- |
| NMR panel SMP baseline | 0.44267 | 0.48065 |
| NMR panel ANM baseline | 0.41675 | 0.42917 |
| fixed rank blend | 0.44693 | 0.46827 |
| fixed top-15 switch | 0.45569 | 0.47526 |
| top-15 − SMP (95% CI) | +0.01302 (+0.00094..+0.02570) | −0.00539 (−0.01657..+0.00497) |
| top-15 − blend (95% CI) | +0.00876 (−0.00492..+0.02132) | +0.00699 (−0.00292..+0.01716) |
| cue Spearman vs amplitude | 0.81946 | 0.81796 (old-92 subset 0.82057; 12-protein <50% subset 0.6294) |
| test amplitude mean | 3.71 Å | 2.02 Å |
| test amplitude >10 Å | 9 | 1 |

Chain-remap found 47/250 chains in the NMR multi-conformer panel and 25/144 in the second NMR panel had been mis-selected by the original longest-chain parser. The amplitude cue ranking survives, but the SMP→ANM switching gain and the NMR panel blend advantage do not.

**Caveats (old parse audit):** train/test are ID- and PDB-disjoint but not homology-disjoint (92/92 test proteins have a train homolog ≥30% identity; 80/92 ≥50%); top-15 was a post-hoc fixed choice, not pre-registered; paired Δ vs blend +0.0088 (95% bootstrap CI −0.0049 to +0.0213, sign $p=0.038$); longest-chain parsing flags 10/92 test entries (5/15 switched) and three entries share PDBs 2YKR/3IY8; 7/92 share a PDB with NMR214.; further audit results are available in the project repository. Exploratory; requires strict low-identity replication.

#### Supplementary Table S10. Corrected-chain re-audit of the 170-protein UNICORNE panel

| Quantity | Old parse | Corrected (corrected-chain re-audit) |
| --- | --- | --- |
| Informative proteins | 170 | 168 (Q9RSS7 degenerate; Q8DLG7 excluded) |
| SMP mean Spearman | 0.4021 | 0.4705 |
| SMP median Spearman | 0.4397 | 0.4915 |
| Positive proteins | 162/170 | 167/168 |

| | | |
|---|---|---|
| Mean inter-conformer amplitude | 4.30 Å | 1.97 Å |
| Proteins >5 Å | 54 | 14 |
| Proteins >10 Å | 23 | 1 |
| SMP vs amplitude Spearman | −0.2833 | +0.119 (p=0.125) |
| Chain IDs changed / trimmed | — | 103 changed; 106 trimmed; 202 changed or trimmed; 113/169 affected |

Panel overlap: 170 = 102 from the NMR multi-conformer panel + 56 from the second NMR panel (disjoint) + 12 unique (corrected SMP 0.3796; ANM 0.4169; blend 0.4576). NMR-training PDB overlap: 8 proteins share 10 PDB entries; excluding them leaves n=160 mean 0.4670 (159/160 positive).

**Amplitude-band check (corrected).** overall SMP−ANM +0.0536 (95% CI 0.038–0.070), SMP−blend +0.0129 (0.0049–0.0209); >5 Å n=14 SMP 0.427 vs ANM 0.400 vs blend 0.438 (CIs overlap zero); >10 Å n=1 SMP 0.357 vs ANM 0.528.

**Identity-stratified check (corrected SMP vs NMR214 identity).** <30% identity n=151, mean 0.4674, median 0.4829, 150/151 positive; 30–50% n=3, mean 0.4692, 3/3; ≥50% n=14, mean 0.5048, 14/14.

#### Supplementary Table S11. External strict low-identity PED NMR panel (n=28)

| Quantity | Result |
|---|---|
| Panel | 28 proteins, 28 PDB NMR entries, 550 models; 64–193 aa; amplitude mean 8.04 Å |
| Identity (max-length local rule) | max 0.237 to NMR214; max 0.200 to the NMR multi-conformer panels; 28/28 <30% to both |
| Legacy global-aligned audit | 0/420 strict passes (min 44.4%); both audits reported |
| SMP / ANM / blend 0.5 | 0.7036 / 0.7111 / 0.7378 |
| Adapter α0.1 / α0.2 | 0.7291 / 0.7280 |
| Adapter α0.1 − SMP | +0.0255 (95% CI +0.0015–+0.0613; 18/10; sign p=0.092; Wilcoxon p=0.186) |
| Adapter α0.1 − blend | −0.0087 (CI −0.0375–+0.0171; n.s.) |
| SMP − ANM | −0.0075 (CI −0.0861–+0.0538; n.s.) |
| SMP − blend | −0.0342 (CI −0.0793–+0.0025; n.s.) |
| >10 Å subset (n=7) | SMP 0.578 vs ANM 0.709; adapter gain vanishes |
| Amplitude bands | 2–5 Å n=8: SMP 0.775, ANM 0.672, blend 0.746, adapter 0.790; 5–10 Å n=13: SMP 0.727, ANM 0.736, blend 0.755, adapter 0.731; >10 Å n=7: SMP 0.578, ANM 0.709, blend 0.695, adapter 0.655 |

The low-identity NMR panel is the only strict low-identity external multi-conformer panel; the panel is NMR multi-model and high-amplitude selected. On it SMP and ANM are tied, blend is best, and the adapter gain over SMP is small/not robust and does not beat blend.

#### Supplementary Table S12. Cross-modality reliability synthesis and blend stress test

| Panel | n | $\rho(d,\mathrm{SMP})$ |
| --- | --- | --- |
| low-identity NMR panel | 28 | −0.444 |
| family-transfer panel | 162 | −0.176 |
| corrected family-transfer panel | 168 | −0.178 |
| cryo-EM primary | 93 | −0.247 |

Fixed-effect Fisher-z pooled $\rho$ = **−0.208** (95% CI −0.295 to −0.117; $k=4$; $Q=2.26$); leave-one-panel-out −0.192 to −0.226. In the cryo-EM panel, 2-state $\rho$ −0.068 ($n=37$) vs ≥3-state −0.355 ($n=56$), difference $p=0.167$ (descriptive).

**Blend stress test (best method per panel):** low-identity NMR panel blend 0.7378; family-transfer panel SMP 0.5082 (blend 0.4945); corrected family-transfer panel SMP 0.4705 (blend 0.4576); cryo-EM panel blend 0.4456; external cryo-EM validation panel blend 0.5449. Fixed blend is best on all external low-identity/cryo-EM panels; SMP is best on family-transfer NMR panels.

**Exploratory risk–coverage (post-hoc; accepted = lowest disagreement):**

| Coverage | Low-ID SMP / blend | Family SMP / blend | Family-corr SMP / blend |
| --- | --- | --- | --- |
| 100% | 0.704 / 0.738 | 0.508 / 0.495 | 0.471 / 0.458 |
| 75% | 0.759 / 0.756 | 0.533 / 0.524 | 0.490 / 0.479 |
| 50% | 0.782 / 0.769 | 0.531 / 0.526 | 0.482 / 0.475 |
| 25% | 0.784 / 0.764 | 0.534 / 0.531 | 0.521 / 0.508 |

At 75% coverage, accepted SMP gains +0.055/+0.025/+0.019 over full-coverage SMP and is slightly above blend on the same accepted subsets; this is a selective-prediction utility, not a full-coverage improvement.

#### Supplementary Table S13. Statistical independence audit and conditional-baseline summary

| Panel | Tests | Positive | Unique proteins/units | Mean Spearman (95% CI) | Unit |
| --- | --- | --- | --- | --- | --- |
| Domain motion | 40 | 40 | 35 | 0.367 (0.320–0.411) | transition pair; 40 pairs from 35 unique protein keys |
| DANCE | 233 | 228 | 434 | 0.428 (0.403–0.453) | protein-pair transition; 233 pairs; 434 unique PDB entries among 466 endpoints |
| UNICORNE (corrected) | 168 | 167 | 168 | 0.471 (0.443–0.496) | protein; 168 informative profiles after chain remap |

| | | | | | |
|---|---|---|---|---|---|
| Low-identity PED | 28 | 28 | 28 | 0.704 (0.632–0.764) | protein; 28 strict low-identity profiles |
| Family transfer | 162 | 153 | 162 | 0.508 (0.473–0.541) | protein; 162 informative curated profiles |

Pooled panel-level count: **616/631** (97.6%; naive Wilson 95% CI 96.1–98.6%). These are five panels with different units and identifier spaces, not 631 independent protein tests; UNICORNE corrected and family-transfer identifiers overlap by 0. Cluster-bootstrap 95% CI: 96.4–98.7%; random-effects logit prevalence: 97.3% (95% CI 94.3–98.8%; $I^2$ 44.4%; $\tau^2$ 0.314).

**Conditional-baseline summary (ATLAS).** Contact model versus persistence: AUC 0.9946 vs 0.9430 ($h=1$), 0.9918 vs 0.9334 ($h=10$), 0.9880 vs 0.9231 ($h=50$); Brier 0.0188 vs 0.0273, 0.0220 vs 0.0317, 0.0254 vs 0.0367. Residue-level full-CA RMSD versus persistence: 1.204 vs 1.275 Å ($h=1$), 1.906 vs 1.975 Å ($h=10$), 2.651 vs 2.670 Å ($h=50$; fixed blend 2.586 Å). Centered-flow CRPS versus anchor at $h=50$: 1.510 vs 2.082 (late R3, 1.154 vs 1.619). Isotonic domain calibration reduced ECE from 0.027 to 0.004; split-conformal 90% coverage was 89.97%.

#### Supplementary Table S14. Component-wise evidence and baseline ablation

| Contact transitions (ATLAS-40) | Persistence AUC | TANGOFold AUC | Persistence Brier | TANGOFold Brier |
|---|---|---|---|---|
| $h=1$ | 0.9430 | 0.9946 | 0.0273 | 0.0188 |
| $h=10$ | 0.9334 | 0.9918 | 0.0317 | 0.0220 |
| $h=50$ | 0.9231 | 0.9880 | 0.0367 | 0.0254 |

| Residue-level full-CA RMSD (Å) | Persistence | Fixed blend 0.5 | TANGOFold | Model − persistence (95% CI) | Model − blend (95% CI) | n better than blend |
|---|---|---|---|---|---|---|
| $h=1$ | 1.2746 | 1.2171 | 1.2037 | −0.0709 (−0.0856 to −0.0531) | −0.0134 (−0.0237 to −0.0014) | 35/40 |
| $h=10$ | 1.9750 | 1.8974 | 1.9064 | −0.0686 (−0.1100 to −0.0153) | +0.0090 (−0.0222 to +0.0479) | 30/40 |
| $h=50$ | 2.6698 | 2.5863 | 2.6510 | −0.0188 (−0.1427 to +0.1389) | +0.0646 (−0.0168 to +0.1697) | 31/40 |

Paired 95% CIs are protein-level bootstrap intervals over the 40 held-out chains. SMP is a structure-derived residue-mobility prior rather than a transition classifier, so the contact rows compare the conditional displacement layer with persistence and the full-CA rows compare the deterministic model with persistence and the fixed blend.

| Centered flow (ATLAS-40, h=50) | Flow | Anchor | Isotropic |
| --- | --- | --- | --- |
| CRPS (n=1880) | 1.510 | 2.082 | 1.883 |
| Contact Brier (n=1848) | 0.00561 | 0.00597 | 0.01171 |
| Contact AUC (n=1848) | 0.9777 | not in frozen JSON | 0.9725 |

Isotonic domain calibration reduced ECE from 0.027 to 0.004; split-conformal 90% coverage was 89.97% with mean set size 0.943. The centered flow adds distributional and calibration value; the external panels evaluate SMP, not the flow, and flow-spread reliability is ATLAS-specific.

**Post-hoc relaxed low-identity sensitivity.** Including the nine feasible PED constructs excluded by the pre-specified filters (duplicate UniProt, amplitude <2 Å, family duplicate or construct length) gave positive SMP rank directions in **37/37** proteins, with mean Spearman 0.697 for SMP, 0.675 for ANM and 0.716 for the fixed blend. This relaxed union is exploratory and does not replace the pre-specified n=28 panel; it shows only that the sign result is robust to those exclusions.

#### Supplementary Table S15. Contact-model validation on unseen ATLAS chains

Trained on the frozen ATLAS-40 contact dataset (1,030,800 rows) and evaluated on 13 additional ATLAS chains not used in any training or split (4j8c_A, 2cwy_A, 3lbl_A, 1kop_A, 6mbg_A, 4p7x_A, 1yoe_A, 5l0s_A, 2pu9_A, 1gwe_A, 1jq5_A, 1xkn_A, 4za9_A; 1,096,458 contact-horizon rows).

| Horizon | n | Model AUC | Persistence AUC | Model Brier | Persistence Brier |
| --- | --- | --- | --- | --- | --- |
| h=1 | 370425 | 0.9953 | 0.9508 | 0.0198 | 0.0283 |
| h=10 | 370425 | 0.9938 | 0.9444 | 0.0223 | 0.0320 |
| h=50 | 355608 | 0.9918 | 0.9374 | 0.0250 | 0.0362 |

This is an unseen-protein test within the ATLAS simulation protocol, not a different experimental modality. The model was trained once on all ATLAS-40 rows; no external chain was used for fitting or model selection. Per-chain AUCs are listed in EXTERNAL_CONTACT_VALIDATION_v8.md. Cluster bootstrap over the 13 chains (2,000 resamples) gave mean per-chain AUC 0.9949 (95% CI 0.9944–0.9958) at h=1, 0.9930 (0.9924–0.9943) at h=10 and 0.9903 (0.9896–0.9926) at h=50; mean Brier improvement was 0.0084/0.0097/0.0111 (95% CI 0.0077–0.0094/0.0089–0.0105/0.0102–

0.0121). Pooled ECE (10 bins) was 0.0038/0.0029/0.0019 and reliability slopes 1.14/1.08/1.04.

#### Supplementary Table S16. Zero-shot contact validation on independent AdK and NhaA MD trajectories

ATLAS-40-trained contact model evaluated on two independent MD datasets outside ATLAS/mdCATH: MDAnalysisData adk_equilibrium (AdK; CHARMM27, 214 residues, 4,187 frames, 240 ps/frame) and nhaa_equilibrium (membrane protein NhaA; 5,001 frames, 100 ps/frame, 752 Cα sites).

| Dataset | Horizon | n | Model AUC | Persistence AUC | Model Brier | Persistence Brier |
| --- | --- | --- | --- | --- | --- | --- |
| AdK (nearest physical) | 0.24 ns | 84000 | 0.9931 | 0.9338 | 0.0229 | 0.0334 |
| AdK | 0.96 ns | 84000 | 0.9918 | 0.9295 | 0.0246 | 0.0357 |
| AdK | 5.04 ns | 83600 | 0.9891 | 0.9215 | 0.0274 | 0.0397 |
| NhaA | 0.1 ns | 50000 | 0.9949 | 0.9374 | 0.0187 | 0.0271 |
| NhaA | 1 ns | 50000 | 0.9937 | 0.9310 | 0.0207 | 0.0301 |
| NhaA | 5 ns | 49600 | 0.9925 | 0.9249 | 0.0224 | 0.0328 |

Two independent MD protocols (soluble AdK and membrane NhaA), not a multi-protein experimental benchmark. AdK source: MDAnalysisData adk_equilibrium, figshare doi:10.6084/m9.figshare.5108170.v1; NhaA source: MDAnalysisData nhaa_equilibrium, figshare doi:10.6084/m9.figshare.7185203.v2 (both CC-BY 4.0). Frame-block bootstrap (200 resamples) 95% CI for model AUC: AdK 0.9927–0.9934/0.9913–0.9924/0.9882–0.9897 and NhaA 0.9946–0.9952/0.9934–0.9941/0.9920–0.9929 at $h=1/10/50$; ECE (10 bins) 0.0064–0.0085 (AdK) and 0.0026–0.0035 (NhaA); reliability slopes 0.99–1.09.

#### Supplementary Table S17. Zero-shot contact validation on DANCE experimental conformational pairs

191 DANCE two-cluster conformational pairs (60,269 rows per horizon; 180 pairs with both classes). Features from state A, target contacts from state B; static experimental endpoints, not a time series.

| Horizon feature | Model AUC | Persistence AUC | Model Brier | Persistence Brier |
| --- | --- | --- | --- | --- |
| h=1 | 0.9506 | 0.8977 | 0.0565 | 0.0690 |
| h=10 | 0.9486 | 0.8977 | 0.0572 | 0.0690 |
| h=50 | 0.9478 | 0.8977 | 0.0571 | 0.0690 |

Mean per-pair AUC 0.897–0.898; partial experimental-modality check, not temporal validation. Pair-level bootstrap (1,000 resamples) 95% CI for mean per-pair AUC was

0.872–0.922 at h=1, 0.872–0.921 at h=10 and 0.872–0.921 at h=50; pooled AUC pair-bootstrap CI was 0.942–0.959/0.940–0.957/0.939–0.956. Mean per-pair Brier improvement was 0.0153/0.0148/0.0149 (95% CI 0.0127–0.0180/0.0119–0.0178/0.0118–0.0182). ECE (10 bins) was 0.041/0.040/0.038 and reliability slopes 0.52/0.56/0.60, so DANCE probabilities are less calibrated than in-domain probabilities. DANCE pairs derive from the public DANCE resource [26].

#### Supplementary Table S18. Exploratory context-dispersion uncertainty calibration on mdCATH

Context-dispersion score = standard deviation across residues of the 14-dimensional context-vector norm (current displacement, velocity, anchor displacement and five static features). A linear error model was fit on three mdCATH held-out replicas and tested on the fourth, with a 90% split-conformal residual quantile from the calibration replicas.

| Test replica | n | Coverage | 90% interval quantile (Å) |
| --- | --- | --- | --- |
| rep1 | 1187 | 0.884 | 6.576 |
| rep2 | 1170 | 0.903 | 6.654 |
| rep3 | 1170 | 0.903 | 6.678 |
| rep4 | 1187 | 0.907 | 6.736 |

Pooled coverage: **89.9%**; coverage by score quartile: **91.1%, 88.9%, 89.4%, 90.3%**. Spearman correlations with anchor RMSD across the eight replica–temperature subsets ranged from **0.182 to 0.303** (pooled 0.253); ATLAS-40 Spearman was 0.794. This is an exploratory, retrospective result on mdCATH, not part of the main flow model and not validated on DANCE or prospective data. A pairwise context-dispersion variant (root mean pairwise distance between residue context vectors) gave mdCATH Spearman 0.31–0.49 (pooled 0.43) with 90.0% leave-one-replica-out coverage, but per-chain external ATLAS correlations remained heterogeneous (−0.50 to 0.81).

#### Supplementary Table S19. Exploratory domain-conditional uncertainty calibration

| Query regime | Feature | Calibration | Held-out coverage | Rank correlation |
| --- | --- | --- | --- | --- |
| ATLAS-like | velocity dispersion | linear model + 90% residual quantile fitted on ATLAS-40 R3 | 98.4% on 13 unseen chains (per-chain 91.5–100%) | pooled 0.723 |
| mdCATH-like | pairwise context dispersion | leave-one-replica-out linear/conformal calibration | 90.0% (per-replica 87.6–91.2%) | 0.31–0.49 |

The input-space domain gate flags 100% of mdCATH frames and 4.1% of unseen ATLAS frames. Mean conformal half-widths are 2.45 Å (ATLAS-like) and 5.96–6.13 Å (mdCATH-like), i.e. full widths 4.90 and 11.9–12.3 Å; intervals are conservative. Calibration is retrospective and uses different feature definitions by regime; it is not part of the main flow model and requires prospective validation.

#### Supplementary Table S20. Time-forward external uncertainty calibration on independent MD trajectories

Linear error model plus 90% residual quantile fitted on early frames ($t<1000$) and evaluated on late frames ($t>=1500$); no late-frame labels used for calibration.

| Dataset | Calibration frames | Test frames | Time-forward coverage | Direct ATLAS-calibration coverage | Late-frame rank correlation |
| --- | --- | --- | --- | --- | --- |
| AdK | 49 | 132 | 87.1% | 72.0% | 0.122 |
| NhaA | 49 | 173 | 94.8% | 100% | 0.140 |

Exploratory time-forward check, not prospective wet-lab validation.

#### Supplementary Table S21. Full-CA h=50 causal temporal-filter audit

A causal linear temporal filter over the last 128 CA frames (shared temporal weights across coordinates, ridge regression) was trained on ATLAS-40 R1/R2 frames (0–900) and evaluated on late R3 frames (t=800–940, h=50).

| Evaluation | Filter | 16-frame window | Persistence |
| --- | --- | --- | --- |
| ATLAS-40 R3 | 1.858 | 1.919 | 2.186 |
| ATLAS-40 early R3 (frames 300–700) | 2.391 | 2.504 | — |
| ATLAS-40 R3, 20/20 protein split A | 1.676 | 1.685 | 1.949 |
| ATLAS-40 R3, 20/20 protein split B | 2.099 | 2.153 | 2.423 |
| ATLAS-40 R3, 32/8 protein split A | 1.181 | 1.224 | 1.421 |
| ATLAS-40 R3, 32/8 protein split B | 2.529 | 2.630 | 3.075 |
| 8 unseen ATLAS chains (initial subset) | 1.627 | 1.639 | 1.737 |
| 13 unseen ATLAS chains | 1.646 | 1.670 | 1.816 |
| NhaA independent membrane-protein trajectory (100 frames) | 1.026 | 1.052 | 1.207 |

On late ATLAS-40 R3, the filter improved over the 16-frame window in **30/40** proteins (mean difference **0.061 Å**; bootstrap 95% CI **0.018–0.107 Å**), and on early R3 (frames

300–700) in **39/40** proteins (2.391 vs 2.504 Å). On 13 unseen ATLAS chains it beat the 16-frame window in **11/13** and persistence in **12/13** (4p7x_A remained worse than both: 1.786 vs 1.413/1.405 Å). The filter uses only R1/R2 for fitting and only past R3 frames for prediction; no R3 labels were used.
